# Multivalent pan-serotype neutralizing nanobodies protect against lethal dengue virus challenge

**DOI:** 10.64898/2026.12.22.776050

**Authors:** Domenic Ebert, Bruno Ribeiro De Castro Ramos, Simon Rothbauer, Lea-Sophie Niederer, Stefan Nueske, Armin Scholz, Sandra Maier, Anne Zeck, Jasmin Fertey, Elke Maas, Lotte Coelmont, Johan Neyts, Suzanne J.F. Kaptein, Michael Schindler, Ulrich Rothbauer, Natalia Ruetalo

## Abstract

Dengue is a rapidly expanding vector-borne disease for which no antiviral therapy is approved. The development of antibody-based therapeutics and vaccines against dengue virus (DENV) is constrained by serotype diversity and the risk of antibody-dependent enhancement (ADE). Nanobodies (Nbs) lack an Fc region and thus cannot directly mediate Fcγ receptor-dependent ADE. Here, we used a two-step screening strategy and identified distinct pan-serotype neutralizing Nbs targeting the DENV envelope protein domain III (EDIII). Engineering of bivalent and biparatopic Nb formats led to significantly improved EDIII binding and potent neutralization of all serotypes *in vitro*. Most importantly, two lead candidates demonstrated antiviral activity *in vivo*, and treatment with the biparatopic Nb protected mice from lethal DENV challenge. In summary, our findings highlight the therapeutic potential of Fc-free, pan-serotype-neutralizing Nbs and pave the way for the development of an effective nanobody-based treatment for severe dengue.

## Introduction

Dengue virus (DENV) is an enveloped, positive-sense, single-stranded RNA virus belonging to the *Flaviviridae* family, which is transmitted by *Aedes* spp. mosquitoes. Due to climate change, urbanization, and globalization, the range of these vectors has expanded, facilitating transmission to immunologically naive populations, and by now about half of the world’s population lives in areas where there is a risk of DENV infection ^1^. The viral genome encodes three structural proteins (C, prM/M, and E) and seven non-structural proteins (NS1, NS2A, NS2B, NS3, NS4A, NS4B, NS5) ^2^. Cellular attachment and fusion are mediated by the envelope (E) protein ^3^. DENV comprises four serologically and phylogenetically distinct serotypes (DENV-1 to DENV-4), sharing approximately 60 - 70% amino acid sequence identity across serotypes, which are further subdivided into genotypes and are increasingly co-circulating in endemic regions ^4,5^. Infection with DENV frequently ranges from asymptomatic infection to mild, flu-like dengue fever. However, it can progress to severe dengue characterized by plasma leakage, hemorrhage, and potentially fatal dengue shock syndrome ^6^. Exposure to DENV elicits lifelong, serotype-specific immunity against the infecting serotype.

Notably, secondary infection with a heterologous DENV serotype is associated with an increased risk of severe disease due to antibody-dependent enhancement (ADE) ^7,8^. In ADE, pre-existing antibodies that were fully neutralizing against the primary infecting serotype result in sub-neutralization against the heterologous serotype encountered during secondary infection. These sub-neutralizing antibodies can opsonize the virus and promote Fcγ receptor (FcγR)-mediated entry into myeloid cells such as monocytes, macrophages, and dendritic cells in which the internalized virus evades degradation and productively replicates. Consequently, ADE has been linked to increased viral burden and exaggerated inflammatory responses, thereby contributing to severe dengue ^9–12^.

Despite the dual role of antibodies in DENV infection - protective neutralization versus ADE - there is ongoing development of vaccines and therapeutic antibodies against dengue. To date, two live-attenuated, tetravalent dengue vaccines have received clinical approval: Dengvaxia (CYD-TDV) and Qdenga (TAK-003) ^13,14^. Both vaccines have been shown to elicit adaptive cellular and humoral immune responses ^15^. However, the unpredictable cross-serotype neutralization by vaccine-induced antibodies remains a cause for concern, as it carries the risk of ADE ^16,17^. Among antibody-based therapeutics, two pan-serotype neutralizing monoclonal antibodies - AV-1 and VIS513 - are in the clinical development stage ^18–21^. Both antibodies target the surface-exposed envelope (E) protein, with AV-1 recognizing an epitope within the fusion loop of domain II (EDII) while VIS513 binds to domain III (EDIII). While VIS513 has been shown to retain its neutralizing activity even in the presence of infection-enhancing antibodies ^20^, AV-1 exhibits Fc modifications designed to minimize FcγR-mediated ADE ^19^.

Single-domain antibodies (nanobodies, Nbs), which are derived from the heavy-chain variable domains of naturally occurring camelid antibodies ^22^ offer an attractive alternative to conventional antibodies for the development of neutralizing biologicals, as the absence of an Fc region inherently eliminates FcγR-mediated ADE. Owing to their small size (∼15 kDa) and compact, single-domain fold, Nbs exhibit high chemical and thermal stability, excellent solubility, and rapid tissue penetration ^23^. Nbs can be efficiently selected against diverse epitopes, including cryptic sites on the same antigen, and readily engineered into multivalent or multispecific formats to exploit avidity and enhance functional potency ^24^. In this study, we applied a two-step screening approach to identify cross-reactive Nbs that specifically bind and neutralize all DENV serotypes by targeting the EDIII domain of the DENV E protein. Furthermore, we engineered bivalent and biparatopic Nb formats and characterized them in terms of binding affinities, *in vitro* neutralization potencies and their capability to protect mice from lethal DENV challenge.

## Results

### Identification of DENV-neutralizing Nbs

To generate potential neutralizing Nbs targeting the E protein of all four DENV serotypes, we pursued a targeted immunization strategy (**Supplementary Fig. 1a**). An alpaca (*Vicugna pacos*) was repeatedly immunized with recombinant E proteins and inactivated virus particles (IVPs) covering all four DENV serotypes, complemented by two doses of the tetravalent vaccine Qdenga. The recombinant E proteins contained four mutations in the fusion loop (E_quad_) to minimize immune responses directed against this conserved, immunodominant region ^25,26^. Following confirmation of a robust antibody response by serum ELISA (**Supplementary Fig. 1b**), a Nb phagemid library was generated (library size: 5 x 10^7^ CFU). We selected Nb-presenting phages by two rounds of phage display on passively adsorbed IVPs from all four DENV serotypes, followed by screening of 258 individual clones in phage ELISA, yielding 119 positive hits (**Supplementary Fig. 1c**). Sequence analysis of 60 clones revealed 50 unique Nbs belonging to distinct germline families and displaying substantial diversity within their complementarity-determining region 3 (CDR3). For further characterization, we selected 37 unique Nbs that differed by at least seven amino acids in their sequences (**Supplementary Fig. 1d**) and expressed them as periplasmic extracts (PPEs) in *Escherichia coli* (*E. coli*) (**Supplementary Fig. 2a**). Of those, 32 candidates showed binding to IVPs on protein level (**Fig. 1a**). Simultaneously, all selected Nbs were initially evaluated as PPEs for their ability to neutralize an infectious clone of DENV-2 (DENV-2 IC). As positive control, we used 2A10G6, an antibody that neutralizes all four DENV serotypes ^27^. Notably, of all tested Nb-containing PPEs only treatment with PPEs comprising DV30 and DV32 neutralized DENV infection (**Fig. 1b**) without detectable cellular toxicity (**Supplementary Fig. 2b**). Based on these findings, we selected DV30 and DV32 for further analysis. Both Nbs were produced at larger scale, yielding highly pure proteins (**Supplementary Fig. 2c**). As none of of the tested Nbs induced detectable cytotoxicity (**Supplementary Fig. 2d,e**), we assessed the purified Nbs in DENV neutralization assays, including 2A10G6 as neutralization control. Pre-treatment of DENV-2 IC with DV30 and DV32 efficiently reduced infection of Vero E6 cells in a dose-dependent manner (**Fig. 1c**), with EC_50_ values of 100 nM (DV30) and 630 nM (DV32), respectively. However, compared to 2A10G6 (EC_50_: ∼2 nM) both Nbs displayed approximately 50 - 315-fold lower neutralizing potencies (**Supplementary Table 1**). Similar results were observed in human hepatocarcinoma-derived Huh7.5 cells (**Supplementary Fig. 2f**).

**Figure 1:**
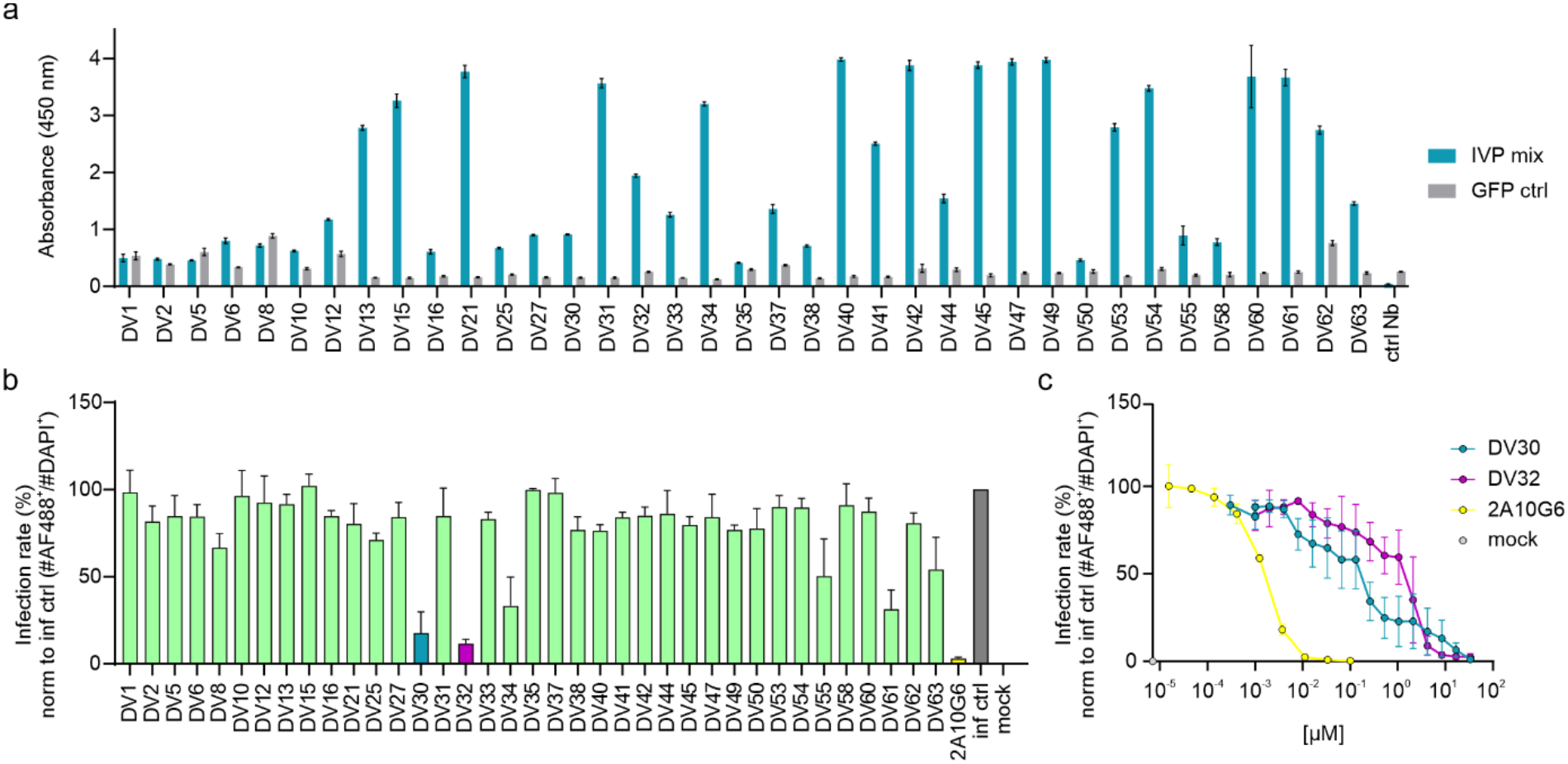
Assessment of binding and neutralization of DENV-specific Nbs. (**a**) Binding of selected Nbs to DENV IVPs of all four serotypes is shown in a Nb-comprising periplasmic extract (PPE) ELISA (n=3). (**b**) Periplasmic extract neutralization assay (PPE-NA) of DENV-2 IC on Vero E6 cells (N=3). (**c**) Dose-dependent neutralization assay using DV30 (N=5), DV32 (N=3) and neutralizing monoclonal antibody 2A10G6 (N=2) for DENV2-IC on Vero E6 cells is depicted. In **b-c** virus was used at an MOI = 0.25 and infection was quantified 72 hpi by immunofluorescence staining against the DENV E protein. Data are shown as mean ± SEM.

### Neutralizing Nb DV30 binds the EDIII domain

Since DV30 exhibited the most efficient neutralization, we aimed to characterize its binding epitope. As a first step, we performed molecular docking simulations of the DENV-2 E protein and DV30 using AlphaFold 3 (AF3). The resulting model suggests that DV30 binds to the EDIII domain, a compact C-terminal domain that serves as the primary receptor-binding region and is known to strongly elicit the formation of neutralizing, predominantly serotype-specific antibodies ^28^ (**Supplementary Fig. 3a**). A similar model with DV32 suggests that it also targets EDIII (**Supplementary Fig. 3b**). To experimentally validate EDIII as binding site for DV30, we expressed and purified the recombinant EDIII from DENV-2 and characterized the interaction by biolayer interferometry (BLI). This revealed a high-affinity interaction, with a dissociation constant (K_D_) of approximately 24 nM (**Supplementary Fig. 3c**).

### Selection of additional Nbs targeting the EDIII domain

Based on these findings, we hypothesized that targeted selection of Nbs against the EDIII domains from the different DENV serotypes could facilitate the identification of additional neutralizing Nb candidates. To this end, we subjected the IVP-enriched DENV Nb phage library obtained after the first panning to a second round of selection against an equimolar mixture of recombinant EDIII domains from all four DENV serotypes (**Supplementary Fig. 4a**). Sequence analysis of 61 clones exhibiting positive binding to the EDIII domains revealed a strong enrichment of Nbs with high sequence similarity to DV30 (**Supplementary Fig. 4b**). In addition to these clones, we identified four previously unidentified Nbs with distinct CDR3 sequences. Among those, DV116 demonstrated binding to the E protein of all four DENV serotypes (**Fig. 2a**). Furthermore, when tested as PPE, DV116 exerted substantial virus-neutralizing activity against DENV-2 IC (**Fig. 2b**) without cytotoxicity (**Supplementary Fig. 4c**). We recombinantly produced DV116 and compared its binding affinity with that of DV30 against the EDIII domains of all four DENV serotypes. DV30 exhibited comparable affinities across all four serotypes, with K_D_ values ranging from ∼8.4 nM for DENV-1 EDIII to ∼24 nM for DENV-2 EDIII. By contrast, DV116 displayed higher affinities for DENV-1-3 EDIII (∼ 1 - 2 nM) but substantially weaker binding to DENV-4 EDIII (∼124 nM) (**Supplementary Fig. 5, Supplementary Table 2**). Both Nbs effectively neutralized DENV-2 in Vero E6 and Huh7.5 cells (**Supplementary Fig. 6a, Supplementary Table 3**). Next, we extended our analyses and assessed the neutralizing activity of DV30 and DV116 using clinical isolates of the four DENV serotypes. Both Nbs neutralized all serotypes, although with different efficiencies (**Supplementary Fig. 6b**). In particular, DV30 displayed cross-neutralizing capacity, with a better EC_50_ against DENV-2, while DV116 showed higher neutralization of DENV-1. Consistent with the lower binding affinity observed by ELISA and BLI for DENV-4 EDIII (**Fig. 2a, Supplementary Fig. 5**), DV116 exhibited no neutralization activity against DENV-4 (**Supplementary Fig. 6b**).

**Figure 2:**
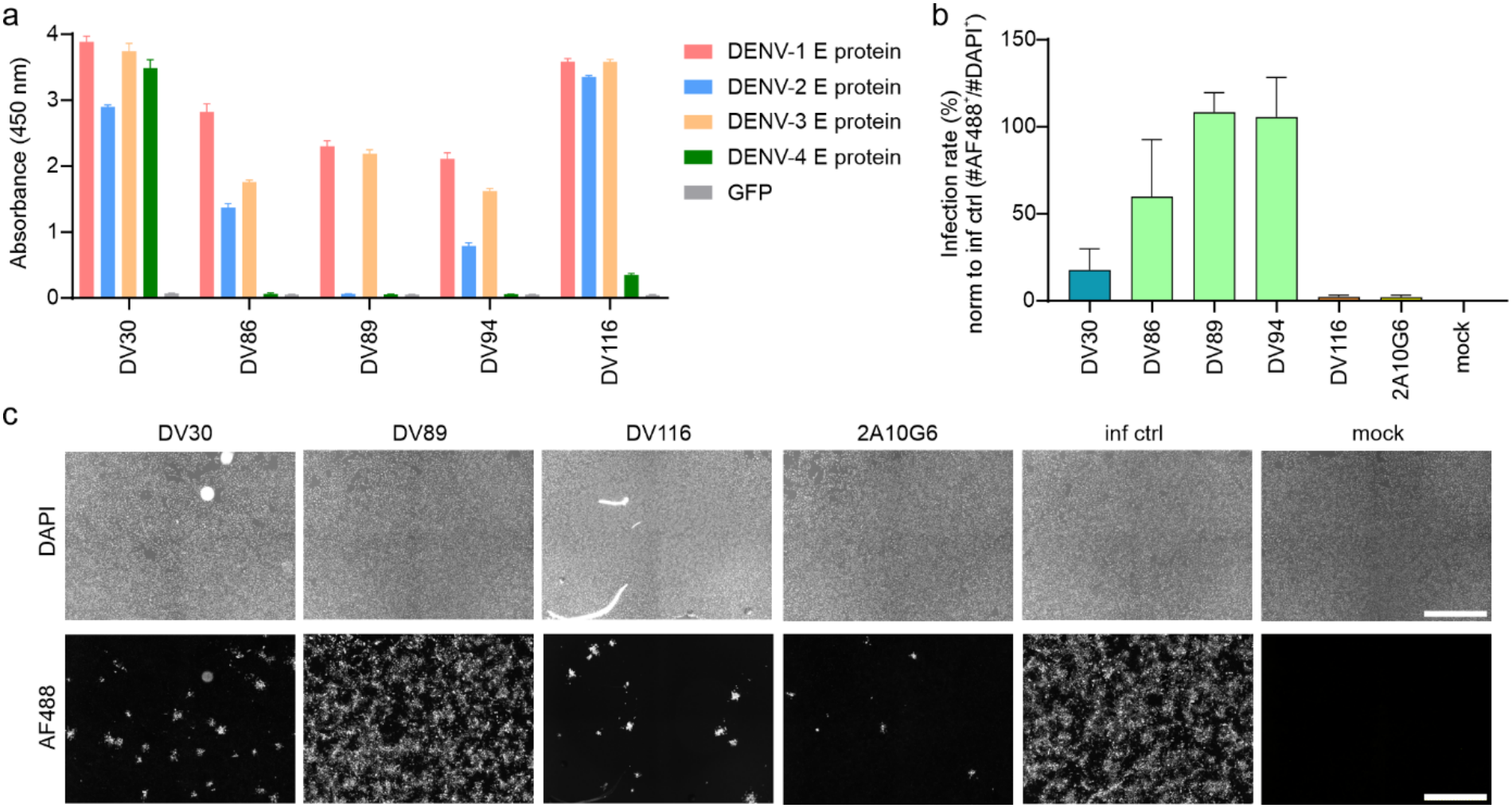
Analysis of selected Nbs after panning against EDIII of different DENV serotypes. (**a**) Binding of DENV E protein of all four serotypes by Nb-comprising periplasmic extract (PPE) is shown by PPE ELISA (n=3). (**b**) PPE-NA of DENV-2 IC on Vero E6 cells is shown (N=3). Virus was used at an MOI = 0.25 and infection was quantified 72 hpi by immunofluorescence staining against the DENV E protein. Data are shown as mean ± SEM. (**c**) Representative images of the PPE-NA shown in (**b**). inf ctrl = infection control. Scale bar: 1000 µm.

### DV30 and DV116 recognize two different epitopes within the EDIII domain

Despite their comparable binding affinities for EDIII, differences in CDR3 sequences and neutralization profiles suggest that DV30 and DV116 recognize distinct epitopes within this domain. To investigate potential combinatorial binding, we performed epitope binning. Both Nbs exhibited binding to DENV-2 EDIII that has been pre-occupied by the other one, indicating simultaneous binding and the formation of a ternary complex (**Fig. 3a**). To delineate the molecular basis of this combinatorial binding, we characterized the interaction footprints of both Nbs by hydrogen-deuterium exchange mass spectrometry (HDX-MS) (**Fig. 3b, c**). Unexpectedly, HDX-MS revealed an overlap in the protected amino acid regions of EDIII, indicating that DV30 and DV116 recognize at least partially overlapping epitopes. To reconcile these apparently contradictory findings, we generated structural models of DV30 and DV116 in complex with the DENV-2 E protein using AF3 (**Fig. 3d, e**). The proposed structures revealed that DV30 adopts a predominantly apical binding mode, driven mainly by interactions involving its CDR3 loop (**Fig. 3d**), whereas DV116 approaches EDIII from a more lateral orientation, with an extended interface involving a larger proportion of the Nb surface (**Fig. 3e**). These different binding geometries may explain how both Nbs are able to bind EDIII simultaneously and might provide a structural rationale for their differential neutralization capacities across the different DENV serotypes.

**Figure 3:**
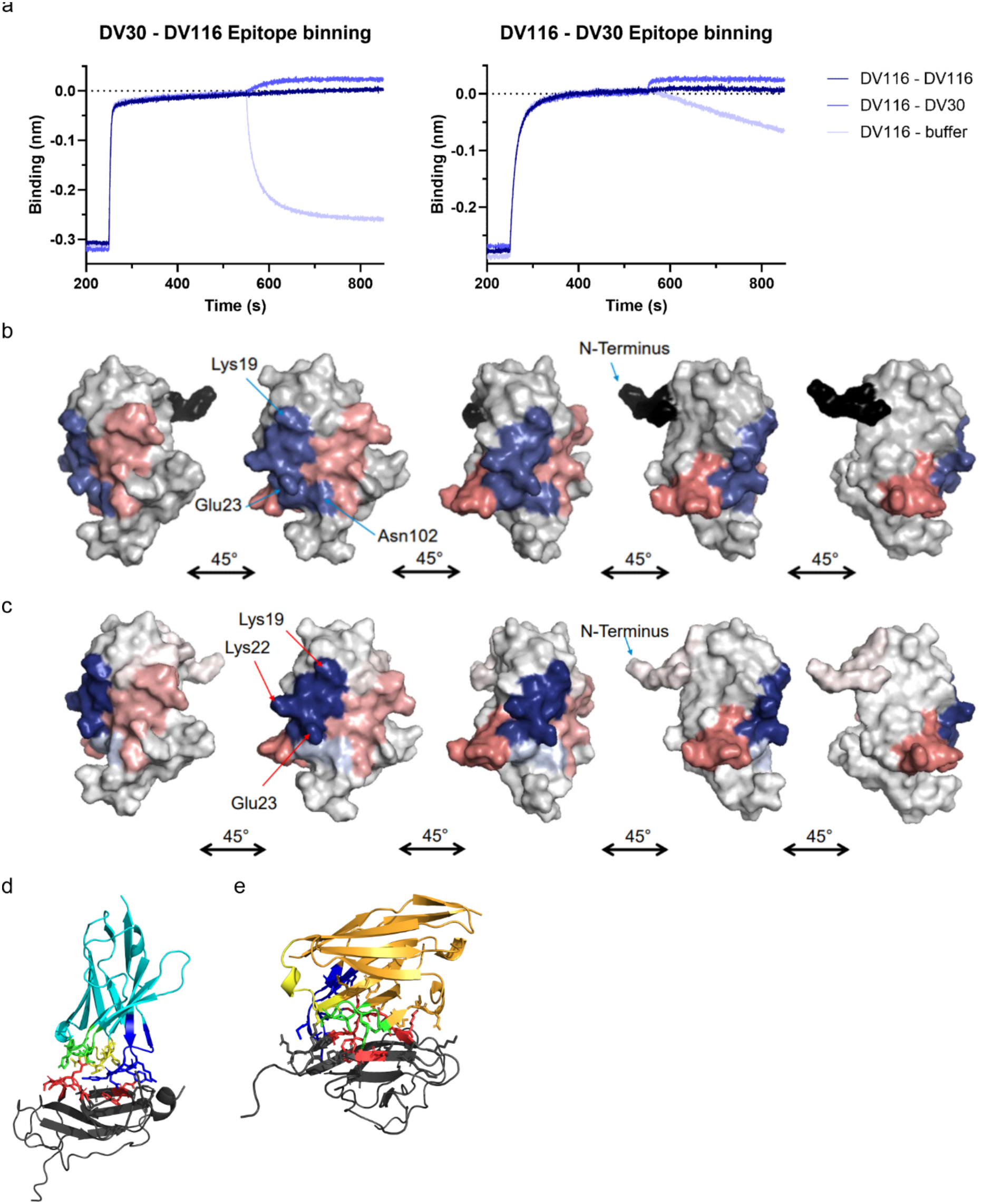
Detailed epitope analysis of DV30 and DV116. (**a**) Epitope binning analysis of DV30 and DV116 on DENV-2 EDIII is shown by biolayer interferometry. First association of DV30 to DENV-2 EDIII followed association of DV116 (left panel) or vice versa (right panel) is shown. (**b, c**) Surface structure model of DENV-2 EDIII (PDBe 2JSF^45^ and the hydrogen-deuterium exchange mass spectrometry (HDX-MS) mapping of DV30 (**b**) or DV116 (**c**). Increased deuterium exchange to hydrogen is shown in shades of red whereas reduced deuterium exchange to hydrogen is shown in shades of blue. (**d, e**) AlphaFold 3 modeling of DV30 (**d**) or DV116 (**e**) interaction with DENV-2 EDIII is shown as cartoon. Amino acid residues at the interface of DV30 or DV116 and DENV-2 EDIII at a distance of 5 Å is shown as sticks. DV30 and DV116 are colored in cyan and orange, respectively, with CDR1-3 depicted in yellow, green and blue (IMGT numbering), respectively, whereas DENV-2 EDIII is colored in black. The surface of DENV-2 EDIII with reduced deuterium exchange validated by HDX-MS is colored red.

### Generation of bivalent and biparatopic Nb formats

Considering that bivalent and biparatopic Nb formats can strongly enhance antigen binding properties compared with their monovalent counterparts ^29^, we engineered two bivalent DV30 and DV116 formats as well as a biparatopic DV30-DV116 construct by combining the Nbs in a head-to-tail orientation via a flexible Gly-Ser linker [(G_4_S)_4_]. All constructs were recombinantly produced and purified (**Supplementary Fig. 7a**). Subsequent determination of binding affinities toward the EDIII domains of the four DENV serotypes revealed strongly enhanced binding properties, with K_D_ values now reaching the low picomolar range (**Supplementary Fig. 7b; Supplementary Table 4**). Notably, while bivDV116 retained its weakest binding toward DENV-4 EDIII (K_D_ ∼ 1414 pM), the biparatopic bipDV30-116 construct showed a more than ten-fold improvement in affinity (K_D_ ∼ 104 pM) toward this serotype. Additional stability analyses of the multivalent Nb constructs and their monovalent counterparts by DSF revealed melting transitions at approximately 54 °C for all Nbs, whereas bivDV30 and bivDV116 showed additional melting transitions at 48 °C and 72 °C, respectively (**Supplementary Fig. 7c and Supplementary Table 5**). Reanalysis following accelerated ageing for 10 days at 37 °C revealed no substantial changes.

### Bivalent and biparatopic Nbs show potent pan-serotype DENV neutralization in vitro

Applying the multivalent Nbs in DENV-2 IC neutralization assays, all three candidates showed potent efficacies with strongly improved EC_50_ values compared to the monovalent versions (**Fig. 4a-c**). Notably, bivDV30 and bipDV30-116 revealed comparable DENV-2 neutralization potencies (0.4 nM and 1 nM, respectively), both substantially exceeding that of bivDV116 (EC_50_: 64 nM). This difference in neutralization potency was consistent across both cell lines, with DV30-containing constructs generally exhibiting 140–170-fold lower EC_50_ values than bivDV116 (**Table 1**). bivDV30 and the bipDV30-116 surpassed the neutralization activity of the positive control antibody 2A10G6 (**Fig. 4a-c**), while no Nb-associated cytotoxicity under the tested conditions was observed (**Supplementary Fig. 8a**). When evaluated against clinical isolates, all three multivalent Nbs neutralized the four DENV serotypes without detectable cytotoxicity (**Supplementary Fig. 8b, c**), with bivDV30 and bipDV30-116 again exhibiting the highest potencies (**Fig. 4d, e Supplementary Fig. 9a, b and Table 1**). Based on their high neutralization efficacies observed against all DENV serotypes *in vitro*, we selected bivDV30 and bipDV30-116 as the two lead candidates for further studies.

**Figure 4:**
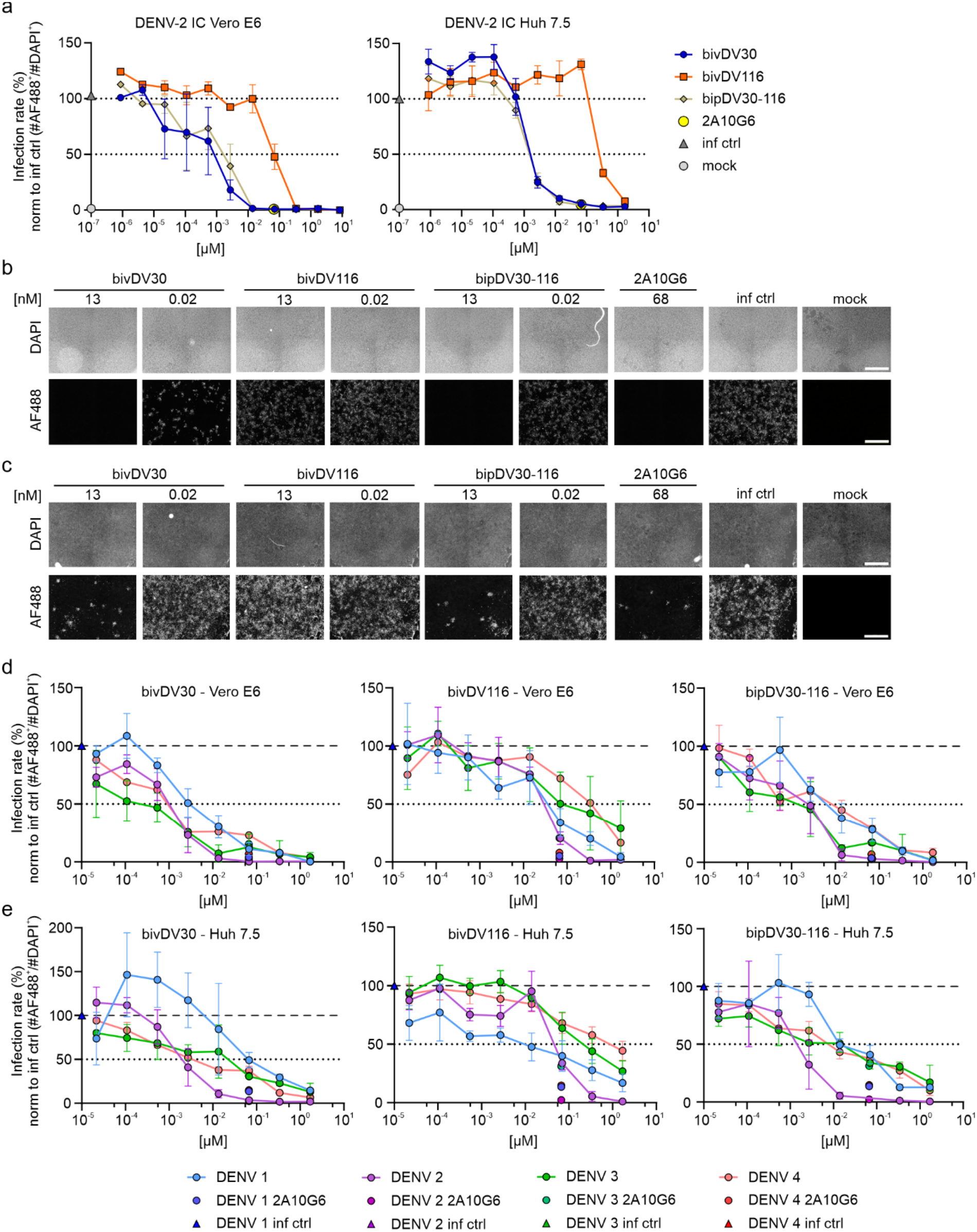
Neutralization response of bivDV30, bivDV116, and bipDV30-116 against all four DENV serotypes in Vero E6 and Huh7.5 cells. (**a**) Dose-response curves of the three Nb candidates against DENV-2 IC at MOI = 0.25. Virus was pre-incubated with five-fold serial dilutions of the Nbs, followed by infection of Vero E6 and Huh7.5 cells, left and right panel respectively. Infection was quantified 72 hpi for Vero E6 and 48 hpi for Huh7.5 cells, by immunofluorescence staining against the DENV E protein. The monoclonal antibody 2A10G6 was used as a positive control at 68 nM. inf ctrl: infection control. (**b**) Representative images of the NA shown in (**a**) for Vero E6 cells. inf ctrl = infection control. Scale bar: 1000 µm (**c**) Same as (**b**) but for Huh7.5 cells. (**d-e**) Same experimental setting as in (**a**), but using clinical isolates for the different DENV serotypes at MOIs = 0.25 in Vero (**d**) and Huh7.5 (**e**) cells. Immunofluorescence staining was performed using the 4G2 antibody. Data are shown as mean ± SEM, N=3.

**Table 1:**
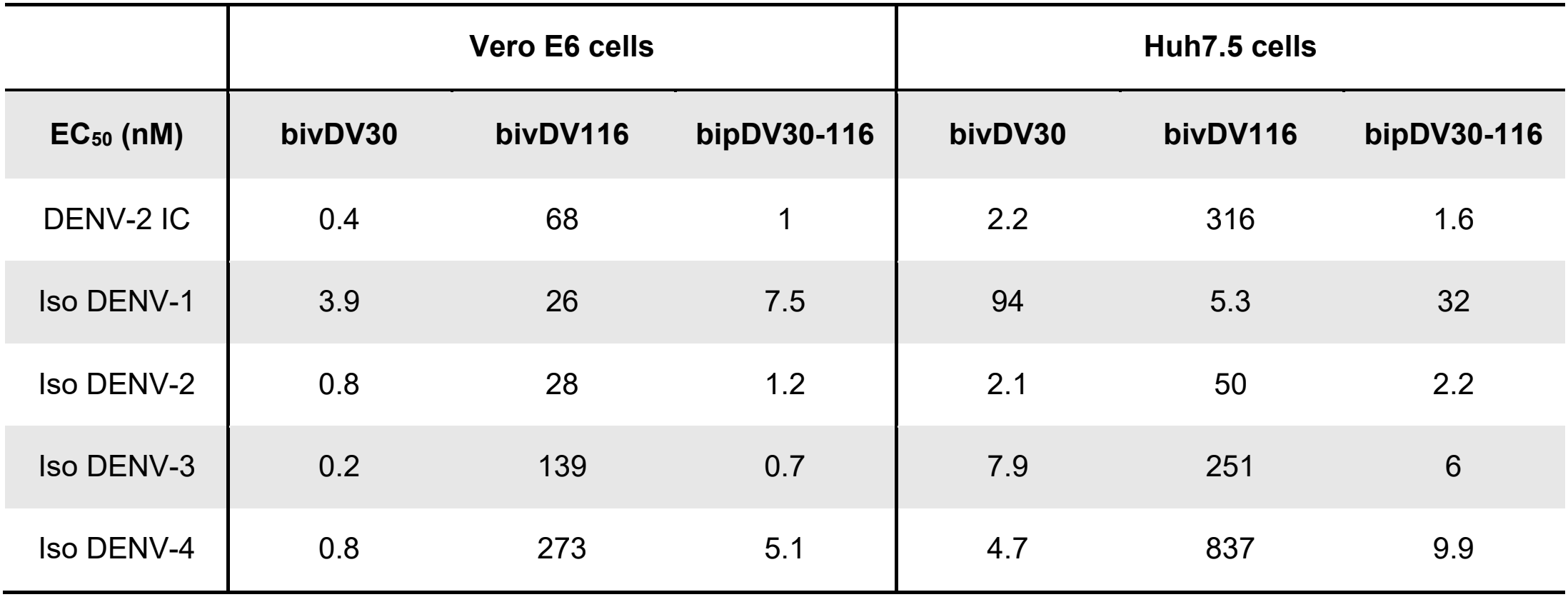
EC_50_ of bivalent, biparatopic Nbs for DENV-2 IC and DENV-1-4 clinical isolates in Vero E6 and HuH7.5 cells.

### Both Nb lead candidates restrict viral dissemination in cell culture

We next assessed whether our Nbs also slow down viral spread in previously infected cells. Therefore, Huh7.5 cells were challenged with increasing MOIs of DENV-2 for 1 h, followed by removal of the inoculum and addition of the multivalent Nbs or 2A10G6. At 48 hpi, both Nbs substantially restricted viral spread dependent on the MOI and comparable to the control antibody (**Supplementary Fig. 10a**). To further characterize the effects of Nbs on viral spread, we monitored infection kinetics using the Huh7 DENV-RC reporter cell line, in which infection-induced nuclear translocation of GFP enables time-resolved monitoring of infection. In this system, at a challenging MOI of 0.5, bivDV30, and to a much lesser extent bipDV30-116, slowed infection kinetics relative to the infection control. This effect was evident from the establishment of spreading infection (∼36 h) and persisted throughout the linear range of viral spread in the culture (**Supplementary Fig. 10b**).

### A biparatopic DENV-specific Nb confers protection against lethal DENV infection in vivo

Finally, we evaluated the antiviral effect of bivDV30 and bipDV30-116 in a lethal DENV-2 infection mouse model. In this model, AG129 mice, which lack both type I (IFN-α/β) and type II (IFN-γ) interferon receptors ^30^, were lethally challenged by intraperitoneal (i.p.) injection of 3 x 10⁶ PFU of DENV-2 RL. Mice were treated with either of the two lead candidates at a dose of 10 mg/kg, while a non-targeting bivalent Nb (bivNC) was administered at the same dose as a negative control. Nbs were administered i.p. once daily for nine consecutive days, with the first dose given 3 h prior to DENV-2 infection, and mice were monitored daily for clinical signs of disease for up to 21 days. Blood samples for viral RNA quantification were collected at the time of peak viremia on day 3 post-infection (**Fig. 5a**). Following lethal DENV-2 challenge, control animals developed severe, progressive disease, characterized by pronounced body weight loss and clinical deterioration (**Fig. 5b**). Treatment with bivDV30 partially mitigated disease severity, whereas bipDV30-116 showed markedly enhanced protection, with treated mice exhibiting minimal weight loss and maintaining or even gaining body weight throughout the study period (**Fig. 5b, c**). Quantification of viral RNA levels revealed comparable reductions in viremia following treatment with either candidate relative to the non-targeting control (0.67 and 0.61 log_10_ reductions for bivDV30 and bipDV30-116, respectively; **Fig. 5d**). Interestingly, despite their similar effects on viremia, the two multivalent Nbs differed significantly in their ability to protect against DENV-related morbidity and mortality. Treatment with bivDV30 increased the survival rate from 11% (1/9) in the control group to 56% (5/9), although this difference did not reach statistical significance. In contrast, treatment with bipDV30-116 resulted in a survival rate of 89% (8/9), representing a significant improvement over the control group (**Fig. 5e**). In summary, while both Nb lead candidates exhibited antiviral activity *in vivo*, only the biparatopic Nb significantly improved survival, indicating a higher protective efficacy against lethal DENV-2 infection.

**Figure 5:**
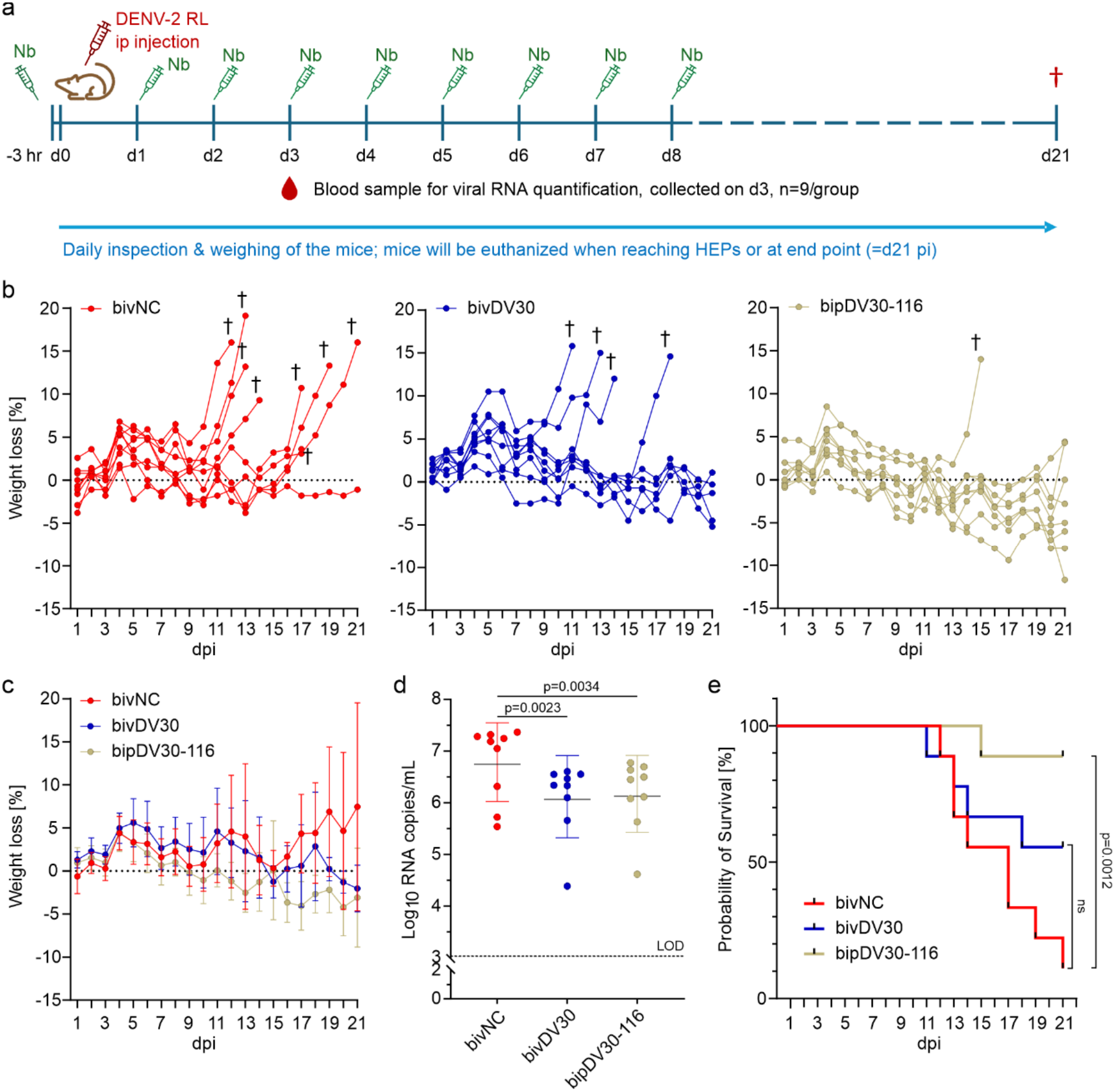
A biparatopic DENV-specific nanobody protects mice against lethal dengue virus challenge. *In vivo* efficacy of bivDV30 and bipDV30-116 in a lethal DENV-2 infection model. The non-targeting bivNC served as a negative control. Group size was 9 animals (N=9) per group. (**a**) Schematic outline of viremia and survival study using the AG129 mouse DENV-2 infection model. (**b**) Individual body weights of DENV-infected mice over the 21-day observation period, expressed as percentage weight loss relative to the initial body weight on d0. Daggers (†) indicate animals that succumbed to infection or reached predefined humane endpoints. (**c**) Group-wise changes in body weight over the course of infection. (**d**) Quantification of circulating DENV RNA in Nb-treated mice at 3 dpi. Each symbol represents an individual animal. The dashed horizontal line indicates the limit of detection (LOD; 3.0 log_10_ copies/ml). P values indicate significant differences based on 2-way ANOVA with Bonferroni’s multiple comparison. (**e**) Kaplan-Meier survival curves of DENV-infected mice receiving the indicated Nbs. P values are indicated for the respective group comparisons based on the Mantel-Cox test; ns, not significant. dpi, days post-infection. Graphs in (**c**) and (**d**) show mean values, and error bars indicate SD.

## Discussion

The rising incidence and global spread of dengue underscore the urgent need for effective antiviral therapies. Despite advances in vaccine development, balanced protection across all four DENV serotypes remains challenging ^16,17,31^. Two monoclonal antibodies, VIS513 and AV-1, have entered clinical development. The EDIII-specific VIS513 retains neutralizing activity despite FcγR-mediated viral uptake, although its functional Fc region leaves a potential risk of ADE at subneutralizing concentrations ^12,20^. Recent phase II data demonstrated antiviral activity of VIS513 in patients with acute dengue ^21^. By contrast, the EDII fusion loop-directed AV-1 incorporates LALA mutations (L234A/L235A) to impair FcγR engagement and mitigate ADE ^19,32^. Despite these advances, no antiviral therapy has yet been approved for dengue treatment.

To avoid ADE from the start, we have developed specific Nbs that combine strong cross-serotype neutralization with an inherently Fc-free architecture. From an initial screen, we identified multiple DENV-binding Nbs of which only two, DV30 and DV32 showed neutralization *in vitro*. As both Nbs target the EDIII we subsequently performed an additional EDIII domain-specific-selection. With this two-step screening strategy, we additionally identified the EDIII-binding DV116 which also showed neutralizing potency. Although previously identified EDIII-specific antibodies were described as predominantly serotype-specific and contribute only marginally to the neutralizing antibody response in humans ^33^, the identification of clinically advanced VIS513 underscores the potential of EDIII as a target for antiviral antibody discovery. Epitope binning and HDX-MS analyses indicated distinct epitopes and binding modes for DV30 and DV116 within EDIII. However, compared with an established neutralizing antibody both monovalent Nbs exhibited only modest neutralization potencies. This was significantly improved through the engineering of multivalent formats. Notably, we observed a direct correlation between changes in the binding properties of multivalent Nbs to EDIII and their neutralizing activities *in vitro*. Bivalent formatting increased DV30 neutralization potency several hundred-fold, while multivalent formatting of DV116 enhanced EDIII binding and extended neutralization to DENV-4. These findings are consistent with the multiple-hit model of flavivirus neutralization, in which affinity, epitope accessibility and binding geometry govern critical antibody occupancy ^34^. Previous studies have linked EDIII binding and antibody occupancy to DENV neutralization ^35,36^. Our data now extend these observations to engineered Nb formats, highlighting the predictive value of recombinant EDIII binding for improved neutralization. However, our data also indicate that binding affinity alone is not sufficient to predict absolute neutralization potency. For example, despite its higher affinity for DENV-2 EDIII, monovalent DV116 exhibited lower neutralization potency than DV30 in Vero E6 cells. Likewise, the improvement in apparent EDIII-binding affinity observed for bivDV116 was accompanied by a comparatively modest increase in functional potency relative to that observed for bivDV30. However, these findings emphasize the contribution of epitope accessibility, binding topology and the structural organization of the E protein on the viral surface. In addition to increased antiviral efficacy, the biparatopic targeting strategy could reduce susceptibility to viral evasion mechanisms, as has already been demonstrated for SARS-CoV-2-neutralizing Nbs ^29,37^. Whether this advantage also applies to bipDV30-116 will be the subject of future studies. Notably, both bivDV30 and bipDV30-116 exerted antiviral activity when administered in cell cultures following an initial infection, thereby limiting subsequent viral spread. These findings might indicate post-infection therapy potential of both candidates.

The most striking finding of our study was the difference in protective efficacy between the two lead candidates in a lethal DENV-2 infection mouse model. Despite comparable i*n vitro* neutralizing potency and similar reduction in circulating viral RNA levels, bivDV30 and bipDV30-116 differed significantly in their ability to protect against disease and death. While bivDV30 increased the survival rate from 11% to 56%, bipDV30-116 provided a significantly better protection, with 89% mouse survival. This discrepancy suggests that additional factors such as differences in pharmacokinetics, tissue distribution, or sustained binding to the target molecule may contribute to the higher neutralization. Furthermore, determination of viral RNA levels at a single time point only partially reflects infectious viral load or clearance dynamics. Consequently, further studies are needed to determine how and whether biparatopic binding to EDIII by bipDV30-116 provides an additional functional advantage *in vivo*. Recently, for a DENV-2 specific Nb targeting EDII, pan-serotype binding but not pan-serotype neutralization was shown. Moreover, protection *in vivo* required preincubation of the viral inoculum with the Nb before infection *ex vivo*, whereas post-infection administration only delayed mortality ^38^.

The small size and modular architecture of Nbs offer advantages for antiviral biologic development, although their Fc-free nature limits systemic half-life and precludes Fc-dependent effector functions. Given the short viremic phase of dengue, prolonged systemic exposure may not be essential ^39^. If required, fusion with albumin-binding Nbs or PEGylation could extend half-life while preserving the Fc-free architecture ^24^. Moreover, the low immunogenicity reported for clinically evaluated Nbs supports their potential for repeated administration ^40,41^.

In summary, our findings establish EDIII as a valuable target for the identification and engineering of broadly neutralizing, Fc-free Nbs against DENV. The observation that enhanced binding to isolated EDIII translates into improved virus neutralization highlights the potential of recombinant antigen-based characterization to facilitate the discovery and optimization of antiviral binders. Moreover, the pronounced protective effect of bipDV30-116 *in vivo* identifies this biparatopic construct as a promising lead candidate for further preclinical development. By combining potent pan-serotype neutralization with an antibody architecture that intrinsically lacks the capacity to trigger classical FcγR-mediated ADE, our approach offers a promising framework for the development of next-generation antibody-based therapeutics against dengue.

## Material and Methods

### Nanobody library generation

Alpaca immunization has been approved by the Government of Upper Bavaria (approval number: 55.2-1-54-2532.0-80-14). Briefly, one alpaca (*Vicugna pacos*) was immunized with H_2_O_2_-inactivated virus particles (IVPs) of DENV-1-4, the live-attenuated tetravalent Qdenga vaccine (TAK-003, Takeda) and DENV-1-4 tetramutant E proteins comprising four mutations in and near the fusion loop (E_quad_) ^25^. In a period of 202 days, the alpaca was immunized six times on day 0, 21, 28, 35, 51 and 198 with the respective antigen mixed with Adjuvant F (Gerbu). For the initial prime vaccination and the five subsequent booster injections, DENV-1-4 IVPs were administered. Additionally, one dose of Qdenga vaccine was administered on day 28 and 51 and 62.5 µg of each DENV-1-4 E_quad_ protein was administered on day 198. On day 202, lymphocytes were isolated from 200 mL of blood by Ficoll gradient centrifugation using lymphocyte separation medium (Carl Roth), and total RNA was extracted using the NucleoSpin^®^ RNA II kit (Machery&Nagel). Subsequently, mRNA was transcribed into cDNA using the First Strand cDNA Synthesis Kit (NEB). The Nb repertoire was isolated by three subsequent PCR reactions using the following primer combinations: (1) CALL001 and CALL002, (2) forward primer set FR1-1, FR1-2, FR1-3, FR1-4 and reverse primer CALL002 and (3) forward primer set FR1-ext1, FR1-ext2 and reverse primer set FR4-1, FR4-2, FR4-3, FR4-4, FR4-5, FR4-6 introducing SfiI and NotI restriction sites for a subsequent subcloning of the Nb library into a pHEN4 phagemid vector ^42^ (**Supplementary Table 6**).

### Nanobody screening

For the selection of DENV-specific Nbs, two consecutive rounds of phage display against immobilized IVPs of DENV-1-4 were performed whereas Nbs, that specifically bind to DENV EDIII were selected in two consecutive rounds of phage display, with selection against IVPs of DENV-1-4 in the first round and against DENV-1-4 EDIII in the second round. Therefore, electrocompetent TG1 *E. coli* cells were transformed with the DENV-Nb library and infected with M13K07 helper phages, resulting in the production of Nb-presenting M13 phages. In each round, 1×10^11^ phages of DENV-Nb library were applied on Nunc Maxisorb^TM^ C96 immuno plates (Thermo Fisher) previously coated overnight with DENV-1-4 IVPs diluted in PBS or 10 µg/mL EDIII of DENV-1-4. Antigen and phages were blocked with 5 % (w/v) milk or bovine serum albumin (BSA) in phosphate buffered saline containing 0.05 % (v/v) Tween 20 (PBS-T) during the first and second round, respectively. Washing stringency was increased with every panning round and bound phages were eluted by incubation for 30 min at RT in 100 mM triethylamine (TEA) at pH 10 (Roth) followed by neutralization with 1 M Tris/HCl pH 7.4. Subsequently, eluted phages were used for infection of TG1 bacteria during exponential growth phase, plated on 2YT-agar selection plates and incubated overnight at 37 °C. Enrichment of DENV-specific phages was assessed by counting the colony-forming units (CFU).

### Phage ELISA

To identify individual DENV-binding Nb sequences after two rounds of phage display, a phage ELISA was performed on a DENV-1-4 IVP mix or EDIII of DENV-1-4. Therefore, phages were produced from single clones of DENV-Nb library containing TG1 cells as described above. For the phage ELISA, Nunc MaxiSorp™ C96 immuno plates were coated overnight at 4 °C with IVPs diluted in PBS, 10 µg/mL EDIII protein of DENV-1-4 or 10 µg/mL GFP control and blocked the next day with 300 µL 5 % (w/v) milk-PBS for 2 h at RT. Afterwards, 200 µL blocking solution was removed and 70µl of phages were added and incubated for 2 h at RT. Wells were washed 4x with 300 µL PBS-T followed by incubation with anti-M13 HRP-labelled detection antibody (Progen) at a concentration of 50 ng/mL for 1 h at RT and washed again 4x with 300 µL PBS-T. For detection of Nb-comprising phages bound to the DENV IVPs or EDIII, One-Step Ultra TMB 32048 ELISA substrate (Thermo Fisher Scientific) was added and incubated until a change in color was visible. The reaction was terminated by addition of 100 µL 1 M H_2_SO_4_ and signal was detected using a Tecan plate reader at 450 nm. Phage ELISA positive clones were defined by 2-fold signal above the GFP control.

### Expression constructs

DNA encoding the domain III of the DENV E protein (EDIII) of serotype 1 (UniProtKB P17763), serotype 3 (UniProtKB P27915) and serotype 4 (UniProtKB Q58HT7) were synthesized by IDT, whereas DNA encoding for DENV-2 EDIII was amplified from plasmid pFK-DVs ^43^, using forward and reverse primers introducing SfiI and EcoRI restriction sites for restriction cloning into pHEN6C expression vector. For bacterial expression of monovalent, bivalent and biparatopic Nb formats, Nb encoding sequences were cloned into pHEN6C expression vector comprising an N-terminal pelB leader sequence and a C-terminal His_6_-tag for IMAC purification. Bivalent (biv) and biparatopic (bip) DENV Nbs constructs were generated by connecting the two Nb coding sequences by a flexible Gly-Ser linker [(G_4_S)_4_] before cloning into pHEN6C expression vector.

### PPE-ELISA

For an initial screening of Nb binding to IVPs or E_wt_ protein of DENV-1-4 (provided by J. Fertey), an ELISA was performed using *E. coli* derived Nb comprising periplasmic extract. Therefore, XL1 *E. coli* was transformed with plasmids comprising Nb-coding sequences flanked N-terminally by a pelB leader sequence to shuttle the Nbs into the periplasm. Nbs are expressed overnight at 30 °C in 10 mL TB medium containing the respective antibiotics. The next day, bacteria was harvested by centrifugation at 3000xg for 20 min at 4 °C, the pellet was resuspended in 100 µL cold TES buffer (0.2 M Tris-HCl, 0.5 mM EDTA, 0.5 M sucrose) per mL expression culture and incubated for 45 min on an end-over-end rotor at 4 °C. Afterwards, 150 µL ¼ diluted TES buffer per mL expression culture was added and incubated for 50 min at 4 °C on an end-over-end rotor. The sample was centrifuged at 2000xg for 15 min at 4 °C and the supernatant was transferred to a fresh tube. For PPE-ELISA, Nunc MaxiSorp™ C96 immuno plates, coated overnight with IVPs diluted in PBS or 10 µg/mL E_wt_ protein of DENV-1-4, were blocked with 300 µL 5 % milk-PBS for 2 h at RT. 200 µL of blocking solution was removed, 70 µL Nb-comprising PPE was added and incubated for 2 h at RT. Afterwards, wells were washed 4x with 300 µL PBS-T and incubated with 0.4 µg/mL horseradish peroxidase-conjugated anti-VHH antibody (Jackson Immunoresearch) for 1 h at RT. For detection of Nb binding, wells were washed again 4x with 300 µL PBS-T, One-Step Ultra TMB 32048 ELISA substrate (Thermo Fisher Scientific) was added and incubated until a change in color was visible. The reaction was terminated by addition of 100 µL 1 M H_2_SO_4_ and the signal was detected using a Tecan plate reader at 450 nm.

### Protein expression and purification

DENV-Nbs and DENV-1-4 EDIII were recombinantly expressed in XL1 *E. coli*. Purification was facilitated by immobilized metal affinity chromatography (IMAC) followed by size exclusion chromatography (SEC) according to standard procedures described for Nbs. Purification was monitored by sodium dodecyl sulfate polyacrylamide gel electrophoresis (SDS-PAGE) and Western Blot. Briefly, protein samples were heated at 95 °C for 10 min in 2x Lämmli-buffer (0.1 M Tris/HCl, 20 % (v/v) glycerol, 4% (w/v) SDS, 10 % (v/v) 2-mercaptoethanol, 0.1 % (w/v) bromphenole blue, pH 6.8) and separated on a 12 % or 15 % SDS polyacrylamide gel followed by protein visualization by InstantBlue® Coomassie protein stain (Abcam). For immunoblotting, proteins were transferred onto a nitrocellulose membrane following SDS-PAGE and visualized using 4.4 µg/mL primary anti-His antibody (3D5, Helmholtz Munich) and 2 µg/mL secondary AF647-labelled anti-mouse antibody (Thermo Fisher).

### AlphaFold 3-based structure prediction and binding epitope identification

Protein structures and protein-protein interactions were modeled using AlphaFold 3 ^44^. Therefore, amino acid sequences of investigated proteins (DENV-2 E protein, UniProtKB: P29990; DV30 and DV32: this study) were inserted into the AlphaFold server. Overall model quality was assessed by predicted template modeling (pTM) and interface predicted template modeling (ipTM) scores, whereas atom accuracy was assessed by the predicted local distance difference test (pLDDT) score. The final protein model was inspected in PyMOL (The PyMOL Molecular Graphics System, Version 3.0 Schrödinger, LLC).

### Biolayer interferometry

Binding kinetics of DENV Nbs were analyzed using an Octet K2 system (ForteBio). First, EDIII of different DENV serotypes were biotinylated by addition of a five-fold molar excess of sulfo-NHS-LC-biotin (Pierce) and incubated for 15 min at RT. Afterwards, free biotin was removed using a Zeba™ Spin desalting column (Thermo Fisher) comprising a 7 kDa molecular weight cut-off (MWCO). Next, 5 µg/mL biotinylated EDIII of different DENV serotypes in Octet buffer (PBS, 0.1% (w/v) BSA, 0.02 % Tween 20, pH 7.4) were immobilized for 40 s on a streptavidin (SA) biosensor (Sartorius), followed by a wash step to remove unbound DENV EDIII. For association step, a serial dilution of 0.1 – 200 nM Nb diluted in Octet buffer or a reference sample containing Octet buffer only were applied and incubated for 300 s followed by a dissociation step for 720 s in Octet buffer. Recorded data were analyzed using the Data Analysis HT 11.0 software and dissociation constants (K_D_) were calculated using a 1:1 binding model and global fitting. For epitope binning, 5 µg/mL biotinylated DENV-2 EDIII was immobilized onto a SA biosensor followed by washing away unbound DENV-2 EDIII. To investigate the simultaneous binding of two different Nbs to DENV-2 EDIII, two consecutive association steps, each lasting 300 s, were performed. In the first association step, the first Nb was added at a molar concentration of 250 nM, while in the second association step, the first and second Nbs were added simultaneously at concentrations of 250 nM each.

### Stability analysis

Stability of Nbs was assessed by differential scanning fluorometry (DSF) using a Rotor-Gene-Q qPCR thermocycler (Qiagen). Therefore, DENV Nbs were diluted to 0.3 mg/mL in PBS and analyzed for their integrity on day 0 and day 10 by DSF and Coomassie-stained SDS-PAGE. For assessment of the Nb melting temperatures, DSF was performed on both days using Nbs at a final concentration of 8 µM in PBS comprising 5x SYPRO orange (Invitrogen). Samples were subjected to a thermal gradient from 25 °C to 95 °C and fluorescence was monitored using excitation and emission wavelengths of 470 nm and 610 nm, respectively.

### Hydrogen-Deuterium exchange mass spectrometry

Hydrogen-deuterium exchange mass spectrometry (HDX-MS) was performed to identify the binding epitopes of DENV-specific nanobodies (Nbs) on DENV-2 envelope protein domain III (EDIII). For complex formation, 4.3 µL of DENV-2 EDIII (93 µM) was mixed with 5 µL of the respective Nb (87 µM for DV30 and 86 µM for DV116) and incubated for 10 min at 25 °C. DENV-2 EDIII without Nbs was analyzed as a reference. Hydrogen–deuterium exchange was initiated by approximately tenfold dilution with phosphate-buffered saline (PBS, pH 7.4) prepared in D₂O, resulting in a final D₂O concentration of 90%. Samples were incubated at 25 °C for 30 s, 5 min, 10 min, or 24 h. The 24 h samples additionally contained 2 M urea to promote unfolding for the determination of system back exchange. Non-deuterated control samples were prepared under identical conditions using H₂O instead of D₂O. At each time point, hydrogen–deuterium exchange was quenched by mixing 10 µL of sample with 10 µL of ice-cold quenching solution containing 400 mM tris(2-carboxyethyl)phosphine (TCEP), 4 M guanidine hydrochloride, and 100 mM ammonium formate (pH 2.5). Samples were immediately flash-frozen in liquid nitrogen and stored at −80 °C until analysis. Prior to injection, samples were thawed and incubated on ice for 3 min in quenching buffer. Online pepsin digestion and chromatographic separation were performed at 5 °C to minimize deuterium back exchange. The LC-MS system consisted of an UltiMate 3000 RSLCnano system (Thermo Fisher Scientific), a temperature-controlled chromatography compartment (SAIDE), and an Orbitrap Eclipse Tribrid mass spectrometer (Thermo Fisher Scientific). Samples were subjected to online digestion using an Enzymate BEH pepsin column (Waters). Digestion and peptide trapping were performed using 0.1% (v/v) formic acid in water (pH 2.5) at a flow rate of 25 µL/min for 3 min, followed by an increase to 100 µL/min over 1.5 min. The resulting peptides were trapped on an ACQUITY BEH VanGuard C18 pre-column (Waters) before separation on an ACQUITY UPLC Peptide BEH C18 analytical column (1.7 µm, 300 Å, 1 × 50 mm; Waters). Peptides were eluted using a linear 10-min gradient from 10% to 60% solvent B at a flow rate of 50 µL/min. Solvent A consisted of 0.1% (v/v) formic acid in water, and solvent B consisted of 80% (v/v) acetonitrile containing 0.1% (v/v) formic acid. The LC eluate was directly introduced into the Orbitrap Eclipse mass spectrometer operated in positive ionization mode with a spray voltage of 3.5 kV, an ion transfer capillary temperature of 250 °C, and a vaporizer temperature of 75 °C. For peptide identification, data-dependent MS/MS acquisition was performed using full MS scans over an m/z range of 300–2000 at a resolution of 60,000, followed by three data-dependent MS/MS scans targeting the three most intense precursor ions. Fragmentation was performed using higher-energy collisional dissociation (HCD) with a normalized collision energy of 30%. MS/MS spectra were acquired in the Orbitrap at a resolution of 60,000. Dynamic exclusion was set to 15 s, with a repeat count of three, and precursor ions with charge states from +1 to +8 were considered for fragmentation. Deuterated and non-deuterated samples were analyzed in MS1-only mode to obtain reliable isotopic distributions for deuterium uptake determination. HDX-MS experiments were performed in triplicate for each exchange time point.

### HDX-MS data analysis

Peptide identification results were used to generate a peptide list, which was imported into HDExaminer software (version 3.4.1). Deuterium uptake was determined from the mass difference between the centroids of the isotopic distributions of deuterated and corresponding non-deuterated peptides. Relative deuterium uptake was calculated by normalizing the measured deuterium incorporation to the theoretical maximum number of exchangeable backbone amide hydrogens. Peptide assignments and isotopic distributions were manually inspected, and only peptides that could be reliably evaluated in at least two of three replicates were included in the analysis. The identified peptic peptides provided 100% sequence coverage of DENV-2 EDIII. However, the N-terminal peptide was excluded from further interpretation due to coelution with other peptides. Differences in deuterium uptake between free DENV-2 EDIII and DENV-2 EDIII in complex with the respective Nb were evaluated to identify regions exhibiting reduced solvent accessibility or altered conformational dynamics upon Nb binding. Unless otherwise stated, statistical analysis was performed using a 99% confidence level in HDExaminer. A threshold of 5% difference in deuterium uptake was applied for identifying relevant changes. Deuterium uptake differences were mapped onto the DENV-2 EDIII crystal structure (PDB: 2JSF ^45^) using PyMOL version 2.5.2.

### Cell culture

All cell lines were maintained at 37°C, 5% CO_2_, and 90% relative humidity. Vero E6 (kindly provided by AG Planz, Tübingen University), Huh7.5 (kindly provided by AG Bartenschlager, Heidelberg University) and Huh7-Lunet-T7 DENV reporter cells (Huh7 DENV-RC (PMID: 33257477), provided by Dr. Mirko Cortese, Heidelberg University) were grown in DMEM media supplemented with GlutaMAX, 10% FCS and 1% Penicillin (100 U/mL) - Streptomycin (100 µg/mL). For the two human cell lines, media also included 1% Sodium Pyruvate, 1% MEM Non-essential amino acids (MEM NEAA) and 1.6% 4-(2-hydroxyethyl)-1-piperazineethane sulfonic acid (HEPES). In the case of the DENV-RC, plasmid was maintained under Puromycin (0.001 mg/mL) and Zeocin (0.0025 mg/mL) selection. Cells were subcultured in T75 flasks every 3-4 days when cultures reached approximately 90% confluency.

### Viruses, stock production, and titration

All experiments involving infections were conducted under biosafety level 3 (BSL-3) conditions. For DENV-2, an infectious clone (DENV-2 IC) was used, which was initially derived from the clinical isolate strain DENV-2 16681 ^43^. The plasmid was provided by AG Bartenschlager (University of Heidelberg). For testing the efficacy of the nanobodies in mice, the DENV-2 Rega Laboratory strain (DENV-2 RL; GenBank MW741553) was used. High-titer stocks of DENV-2 RL were generated as described previously ^46^. DENV-2 IC stocks were generated based on 43. Briefly, for vector linearization, 10 μg of plasm id DNA was linearized with XbaI. The linearized DNA was purified using the Wizard® DNA Clean-Up System (Prom ega), according to the m anufacturer’s instructions. In vitro transcription of DENV-2 RNA was performed using the SP6 RiboMAX™ Large Scale RNA Production System (Promega) with the addition of Ribo m7G Cap Analog (Promega), according to the manufacturer’s instructions. The obtained DENV-2 RNA was purified by phenol-chloroform extraction, followed by chloroform:isoamyl alcohol (24:1) purification and precipitation with sodium acetate (pH 5.2) and isopropanol. The resulting RNA was quantified, aliquoted, and stored at −80 °C. For P0 stock production, 2×10^6^ Huh7 DENV-RC cells were washed with PBS, resuspended in 100 µL PBS containing MgCl₂ and CaCl₂, and mixed with *in vitro*-transcribed DENV-2 viral RNA at 1 µg per 1×10^6^ cells. Cells were electroporated using the Neon transfection system (Invitrogen) with one pulse at 1,300 V for 30 ms and immediately transferred to pre-warmed, antibiotic-free medium. The medium was replaced after 24 h. Once more than 50% of cells displayed cytopathic effects and nuclear GFP translocation, the supernatant was collected, clarified by centrifugation, and stored at −150°C. For amplification, 2×10^6^ Huh7 DENV-RC cells were infected in reduced-FBS media with the P0 stock at an MOI of 0.2 for 1 h at 37°C. Virus-containing supernatants were collected 72 h post-infection (hpi) clarified by centrifugation and stored at −150°C. DENV-2 titers were determined using Huh7 DENV-RC cells and the IncuCyte Live-Cell Imaging system (Sartorius). Briefly, cells were seeded in 96-well plates at 8×10^3^ cells per well and incubated for 24 h. Viral stock was serially diluted two-fold, added to the cells, and incubated for 48 h at 37°C. Infection was quantified at 10× magnification based on virus-induced nuclear translocation of GFP. Total cell number was defined by GFP positivity, whereas the number of infected cells was identified by nuclear GFP localization. Infection rates were calculated as the number of infected cells divided by the total cell number. The multiplicity of infection (MOI) was calculated as the negative natural logarithm of one minus the infection rate. Titer was calculated by multiplying the MOI by the total number of cells and dividing the result by the infection volume. The final viral titer was determined by averaging all data points within the linear range of the infection curve. Titers are expressed as infection units per mL. DENV clinical isolates corresponding to all four DENV serotypes collected as part of a study investigating febrile travelers returning to Germany between 2006 and 2015 ^47^ were kindly provided by Dr. Jasmin Fertey (Fraunhofer Institute, Leipzig), on behalf of Prof. Dr. Jonas Schmidt-Chanasit (University of Hamburg). Stocks are as follows: DENV-1 2522 (Genebank accession number: KU509258.1), DENV-2 3229 (KU509273.1), DENV-3 3140 (KU509282.1) and DENV-4 3274 (KU509287.1). For stock production of clinical isolates, six T175 flasks with 4.5×10^6^ Huh7.5 cells were seeded. On the next day, 6 mL of DMEM-only media containing the clinical isolate at MOIs ranging from 0.0002 to 0.013 were added to each flask for 1 h, followed by an addition of 20 mL of Huh7.5-culture media and incubation at 37°C. At 72hpi, supernatant-containing virus was collected and fresh medium was added to the cells. A second collection was done at 120 hpi. The supernatant was cleared by centrifugation at 4000xg for 10 min at 4°C and layered on 5 mL of 20% sucrose in Ultra-Clear Centrifuge Tubes (Beckman Coulter). Ultracentrifugation was conducted at 30.000 rpm for 3 h at 4°C in an Optima XPN-80 Ultracentrifuge (Beckman Coulter). Pelleted virus was resuspended in Huh7.5-culture media. The resulting virus-containing suspension was aliquoted in 1.5 mL tubes and stored at -150°C for subsequent titration.

### Neutralization assays

Vero E6 and Huh7.5 cells were seeded in 96-well plates at a density of 8,000 cells per well using cell line-specific media. On infection day, viral stocks, either of DENV-2 IC or clinical isolates of the different serotypes at MOI 0.25 were pre-mixed in DMEM only with a serial dilution of Nb-containing PPE (medium-throughput screening purposes) or recombinant Nbs expressed and purified from *E. coli* (classical neutralization assay), and incubated for 1 h at 37°C. Following the pre-incubation, cells were challenged with the virus-Nb mixture. Controls included uninfected cells (Mock), infection-only samples (infection control), and a known neutralizing Ab (2A10G6, Absolute antibody) as a positive control. 1 hpi the inoculum was removed, and fresh cell line-specific medium was added. Vero cells were infected with DENV-2 IC for 48 h or 72 h for clinical isolates. Huh7.5 cells were infected with either DENV-2 IC or clinical isolates for 48 h. Cells were fixed with 4% PFA for 10 min at 37°C. For immunofluorescence, permeabilization was done with 0,5% Triton X-100 diluted in PBS with 1% FCS and glycine (10 mM) for 20 min and blocking with 5% BSA in PBS for 30 min at RT. For detection of the dengue virus envelope (E) protein, DENV-2 IC was stained using the primary antibody GTX127277 (GeneTex) at a 1:1000 dilution for 1 h, whereas clinical isolates were stained using 4G2 (Absolute Antibody) at a 1:200 dilution for 1 h. The secondary antibody (goat anti mouse) was labeled with AlexaFluor™ 488 (AF488) (ThermoFisher), and applied at 1:1000 for 1 h. Finally, cells were stained with DAPI (Sigma-Aldrich D9542). Fluorescence imaging was performed using the Cytation 3 imaging system (BioTek) equipped with a 4 x objective. Images were acquired using the YFP and blue fluorescence channels. Image analysis was performed using Gen5 Image+ software (version 3.17) to automatically identify and quantify AF488-positive infected cells and the total number of cells based on DAPI-stained nuclei. Infection rates were calculated as the percentage of AF488-positive cells relative to the total number of DAPI-positive cells. 50 % inhibitory concentration values (EC_50_) were calculated in Graph Pad Prism 10.1.1. using the variable slope model and combining normalized values.

### Spreading assays

Huh7 DENV-RC or Huh7.5 cells were seeded as described for the neutralization assay. The next day, Huh7.5 cells were infected with the virus for 1 h at variable MOIs (0.25 - 1). Following removal of the viral inoculum, Nbs and 2A10G6 were added at a final concentration of 68 nM, and cells were incubated for 48 h at 37 °C. Subsequent steps were performed as described for the neutralization assay. For the Huh7 DENV-RC spreading assay, cells were infected with the virus for 1 h at MOI = 0.5 and the inoculum was removed. Nbs and 2A10G6 were used at a final concentration of 68 nM. The plate was incubated for 72 h at 37 °C in the IncuCyte Live-Cell Imaging system (Sartorius), measuring in the brightfield and green channel every 6 h. Infection and cell count was determined as previously described in the titration section.

### Efficacy testing of nanobodies in the DENV-2 infection mouse model

Breeding couples of AG129 mice (129/Sv mice deficient in both IFN-α/β and IFN-γ receptors) were purchased from Marshall BioResources (Grimston, East Yorkshire, UK) and bred in-house. The specific pathogen-free status of the mice was regularly checked at the KU Leuven animal facility. Mice (maximum 5 mice per cage, type GM500) were housed in individually ventilated cages (Sealsafe Plus, Tecniplast) at 21 °C, 55% humidity and 12:12 h light:dark cycles. Mice were provided with food and water ad libitum as well as with a cardboard house, gnawing blocks, and cotton as extra bedding material. Allocation to experimental groups was performed randomly. Housing conditions and experimental procedures were approved by the ethics committee of KU Leuven (license DMIT-124/202) following institutional guidelines approved by the Federation of European Laboratory Animal Science Associations (FELASA). To assess the efficacy of the Nbs in the DENV-2 infection mouse model, AG129 mice (both female and male, 15 weeks old, n = 9 per group) were lethally challenged with the DENV-2 RL strain by intraperitoneal (i.p.) injection with 3×10^6^ plaque-forming units (PFU). Nb treatment consisted of once-daily i.p. injections for 9 consecutive days with the DENV-specific Nbs bivDV30 (bivalent, 10 mg/kg) or bipDV30-116 (biparatopic, 10 mg/kg); the non-targeting Nb bivNC (10 mg/kg, unpublished data) was included as negative control. Administration of the Nbs commenced 3 h before the lethal DENV-2 challenge. On day 3 after infection, which is the day of peak viremia, blood was collected and stored at -80 °C until further use (i.e. viral RNA quantification). Mice were observed daily for body weight loss and the development of virus-induced disease. When reaching humane end-points (i.e. body weight loss of ≥20%, hunched posture, ruffled fur, conjunctivitis, movement impairment, lower limb paralysis), mice were euthanized with sodium pentobarbital. On day 21 after infection, the study ended and all surviving mice were euthanized by i.p. injection of sodium pentobarbital (Dolethal, Vétoquinol SA).

### Viral RNA isolation and quantitative RT-PCR

Viral RNA isolation from plasma was performed using the NucleoSpin RNA virus kit (Macherey-Nagel) according to the manufacturer’s instructions. RNA was eluted in 50 μL H_2_O, of which 4 μL eluate was used as template in the quantitative reverse transcription PCR (RT-qPCR) run. Quantification of the DENV-2 RNA copy number was performed on a QuantStudio5 platform (Applied Biosystems) using the one step RT-qPCR iTaq Universal probe kit (Bio-Rad). During RT-qPCR, part of the DENV-2 NS5 region (nucleotides 10,005–10,111) was amplified using primer pair DENV-2 NS5 FwP and DENV2-NS5 RevP, and the PrimeTime® qPCR-ZEN™ Double-Quenched Probe (all from Integrated DNA Technologies, IDT) (**Supplementary Table 7**). Viral RNA was quantified using 10-fold serial dilutions of a DENV-2 NS5 standard curve gBlock consisting of a synthesized gBlock containing 146 bp of the DENV-2 NS5 gene (nucleotides 9,983–10,1283; IDT) (**Supplementary Table 7**). Standard cycling parameters were as follows: 10 min at 50 °C, 3 min at 95 °C, followed by 40 amplification cycles (15 sec at 95 °C and 1 min at 60 °C). Obtained Cq values were converted into DENV-2 RNA copies/ml using the formula y = a ln(x) + b, where a is the slope of the standard curve, b is the y-intercept of the standard curve, and y is the Cq value for a specific sample.

## Data availability

All data supporting the findings of this study are available from the corresponding authors on reasonable request. Source data are provided with this paper.

## Acknowledgments

We thank Desiree Isabelle Frecot for support in Nb selection. We also thank Stijn Hendrickx, Maïlis Darmuzey, Caroline Collard, and the care-takers of the KU Leuven Rega animal facility for technical assistance.

## Author contributions

MS, UR and NR designed and supervised the study. DE and UR performed Nb selection. DE performed purification, recombinant engineering, and biochemical characterization of Nbs. BRDCR, SR, LSN, and NR performed all virus-related experiments. SN and AS immunized the animal. JF provided E protein, E_quad_ protein, and viral particles for immunization and analysis. SM and AZ performed HDX-MS measurements and analysis. EM and SJFK performed mouse infection experiments and analysis. JN and SJFK supervised the experiments at KU Leuven. LC administered the project at KU Leuven. DE, BRDCR, MS, NR and UR drafted the article. All authors contributed to the article and approved the submitted version.

