## Supplemental Material for "Multivalent pan-serotype neutralizing nanobodies protect against lethal dengue virus challenge"

Prof. Dr. Michael Schindler
Institute for Medical Virology and Epidemiology of Viral Diseases,
University Hospital, Tuebingen, Germany
Elfriede-Aulhorn-Str.6, 72076 Tübingen, Germany
E-mail: michael.schindler@med.uni-tuebingen.de
Phone: +49 (0)7071-2987459
Orcid ID: 0000-0001-8989-5813

Prof. Dr. Ulrich Rothbauer,
Pharmaceutical Biotechnology
Eberhard Karls University of Tuebingen
Auf der Morgenstelle 8, 72076 Tuebingen
E-mail: ulrich.rothbauer@uni-tuebingen.de
Phone: +49 (0) 7071 29 72469
Orcid ID: 0000-0001-5923-8986

Prof. Dr. Natalia Ruetalo
Laboratory of Immunology-Biotechnology, Department of Biological Sciences
CENUR Litoral Norte, Sede Salto, Universidad de la República
Rivera 1350, Salto, Uruguay
natalia.ruetalo@litoralnorte.udelar.edu.uy
Phone: +598 473 34 816 int. 3970
Orcid ID: 0000-0001-6798-0443

### Supplementary Information

#### Supplementary Figures

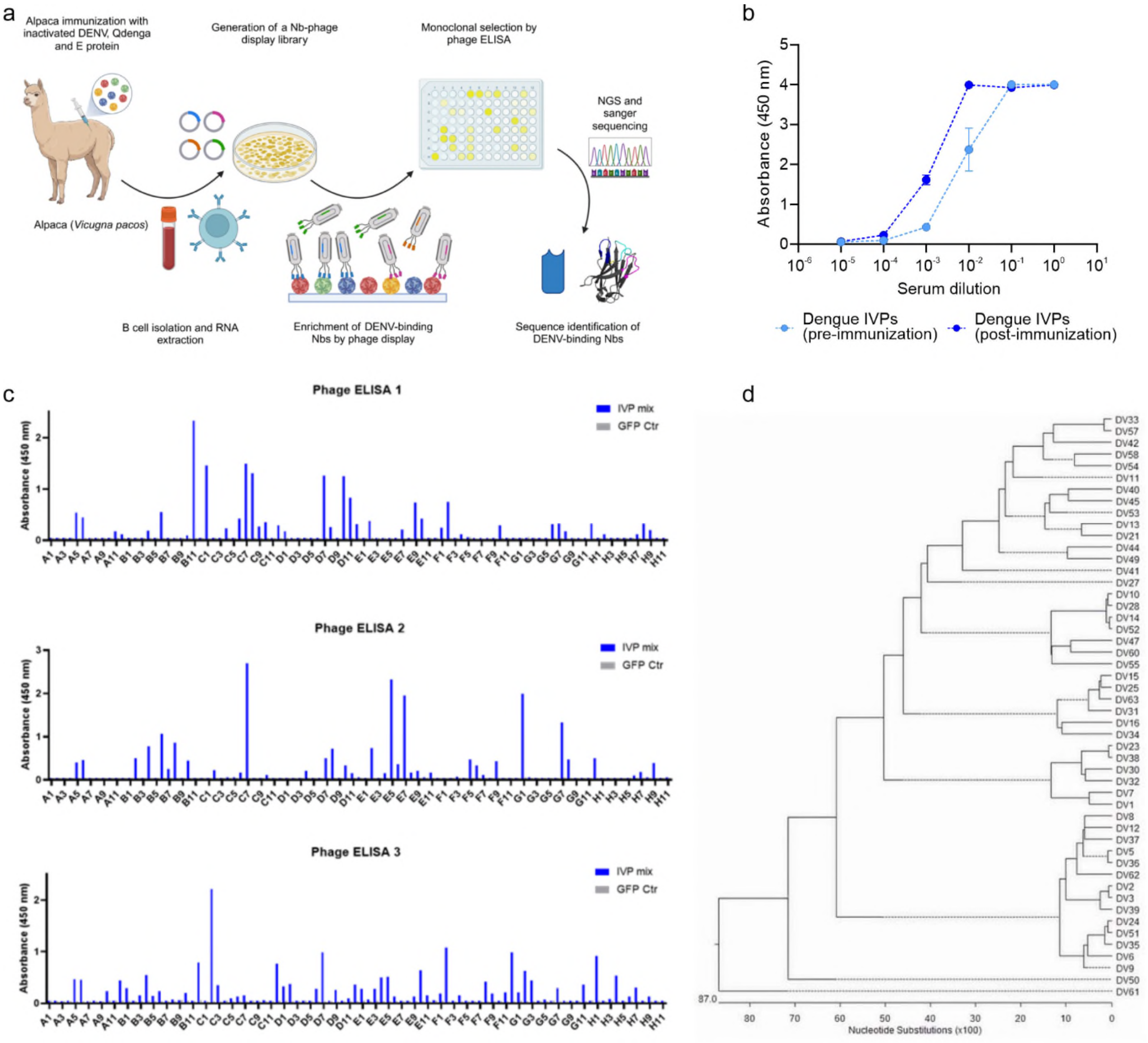



**Supplementary Figure 1**: Immunization and selection of DENV-specific Nbs. (**a**) Schematic overview of the process for generation of DENV-specific Nbs starting with the immunization of an alpaca (*Vicugna pacos*) with a combination of Qdenga vaccine, DENV inactivated virus particles (IVPs) and recombinant DENV $E_{quad}$ protein of all four serotypes followed by the generation of a Nb-phage display library, enrichment of DENV-specific Nbs by phage display and identification of binders by phage-ELISA and sanger sequencing. (**b**) The induction of a humoral immune response is validated by analysis of serum samples pre- and post-immunization by serum-ELISA using DENV IVPs as antigen. (**c**) Identification of DENV IVPspecific Nbs by phage-ELISA. (**d**) Phylogenetic tree of Nb sequences obtained from phage ELISA against DENV IVPs based on a ClustalW alignment.

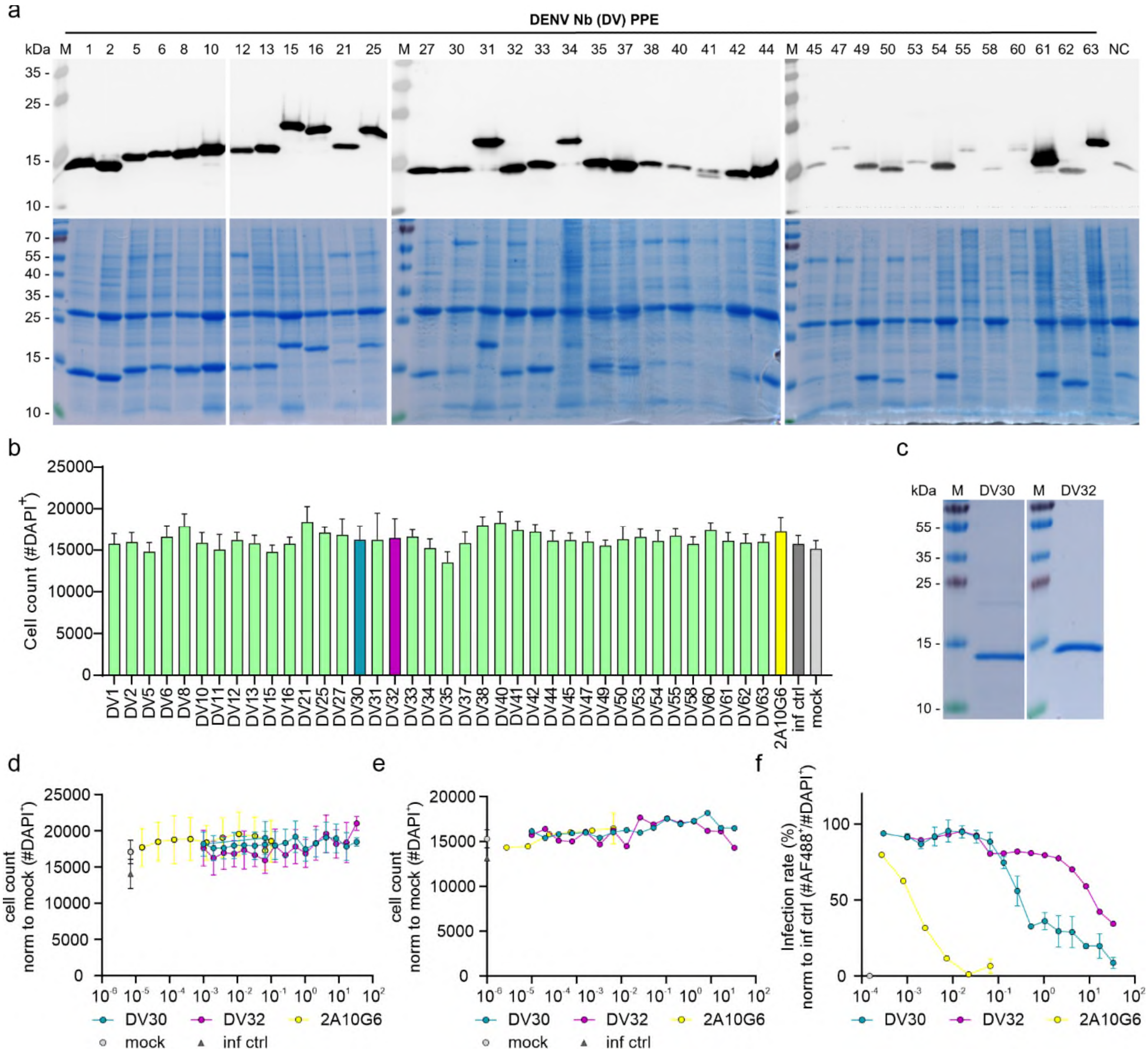


**Supplementary Figure 2**: Initial analysis of binding and neutralization potencies of selected DENV-specific Nbs. (**a**) Western blot (upper panel) and Coomassie-stained SDS-PAGE (lower panel) of selected DENV-specific Nbs produced as periplasmic extract are shown. (**b**) Cell viability of Vero E6 cells in the periplasmic extract neutralization assay (PPE-NA). Total cell number was assessed via DAPI nuclear staining (N=3). Data are shown as mean ± SEM. (**c**) Coomassie-stained SDS-PAGE of 1 µg DV30 and DV32 is shown. (**d, e**) Analysis of cell viability of Vero E6 cells (DV30 N=5; DV32 N=3; 2A10G6 N=2) (**d**) and Huh7.5 cells (DV30 N=2; DV32 N=1; 2A10G6 N=1) (**e**). (**f**) Dose-dependent neutralization assay (NA) using DV30 (N=2), DV32 (N=1), and neutralizing monoclonal antibody 2A10G6 (N=1) for DENV-2 IC at MOI = 0.25 on Huh7.5 cells.

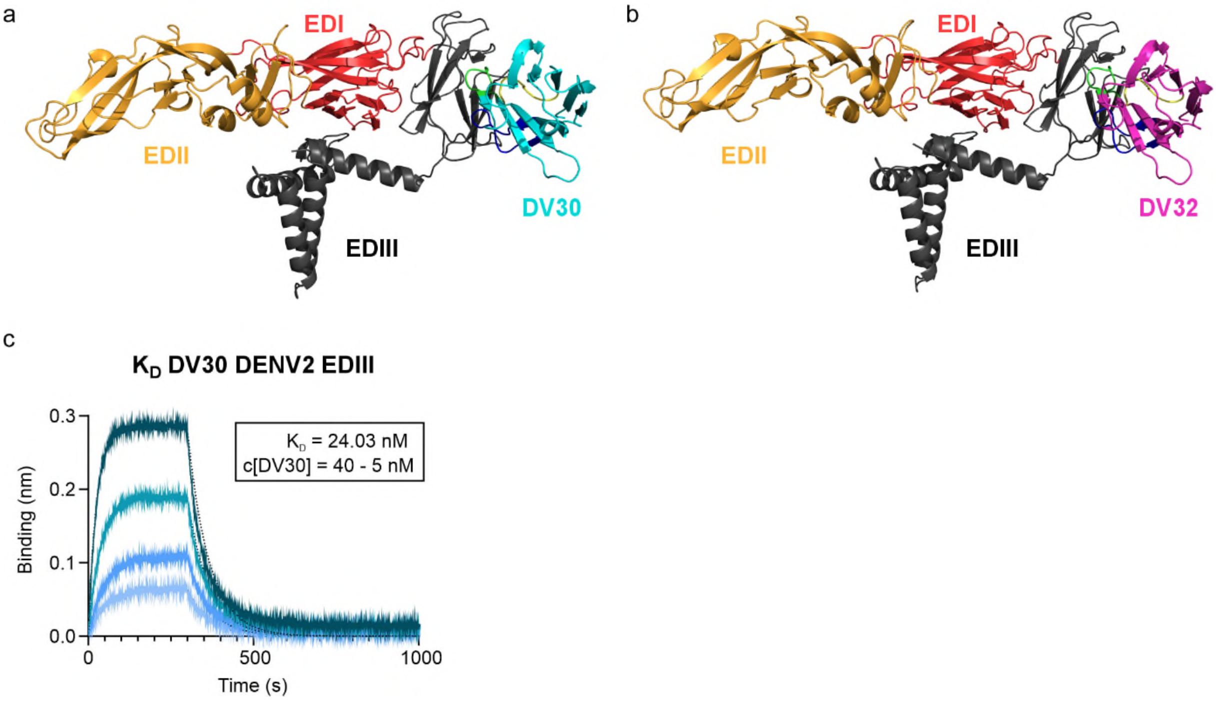


**Supplementary Figure 3**: Identification of DENV E protein domains recognized by DV30 and DV32. (**a, b**) AlphaFold 3-predicted models of DV30 (**a**) and DV32 (**b**) bound to the DENV-2 E protein (UniProtKB: P29990). Domains I, II and III of DENV E protein are colored in red, orange and black, respectively. DV30 and DV32 are shown in cyan and magenta, respectively, with complementary determining regions (CDRs) 1, 2 and 3 highlighted in yellow, green and blue, respectively (IMGT numbering). (**c**) Biolayer interferometry sensogram of DV30 binding to DENV-2 EDIII is shown.

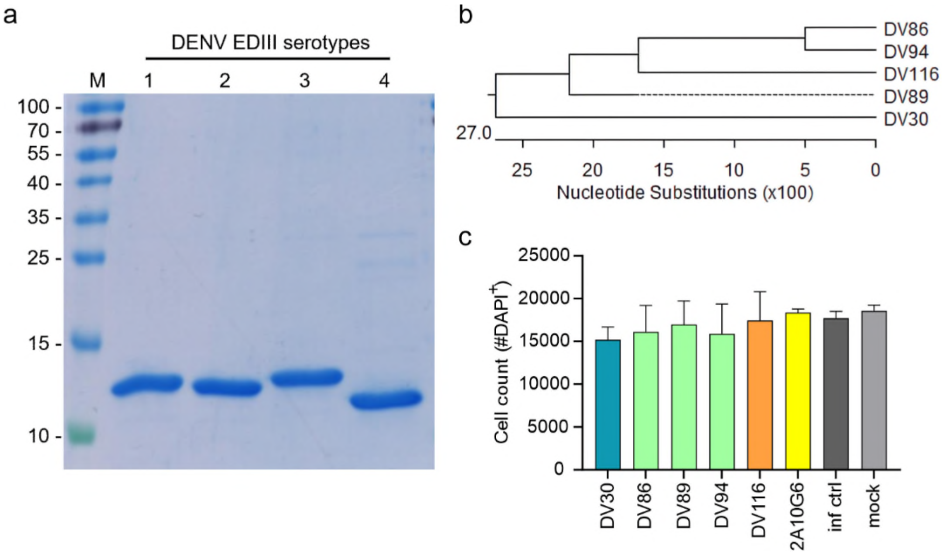



**Supplementary Figure 4**: Selection of additional Nbs binding to EDIII of different DENV serotypes. (**a**) Coomassie-stained SDS-PAGE of 2 µg recombinant purified EDIII of DENV serotypes 1-4. (**b**) Phylogenetic tree based on a ClustalW alignment of selected additional Nbs identified after screening against EDIII of all DENV serotypes including DV30 as a reference. (**c**) Cell viability of Vero E6 cells in PPE-NA using novel identified EDIII-specific Nbs. Total cell number was assessed via DAPI nuclear staining. Data are shown as mean ± SEM; N=3.

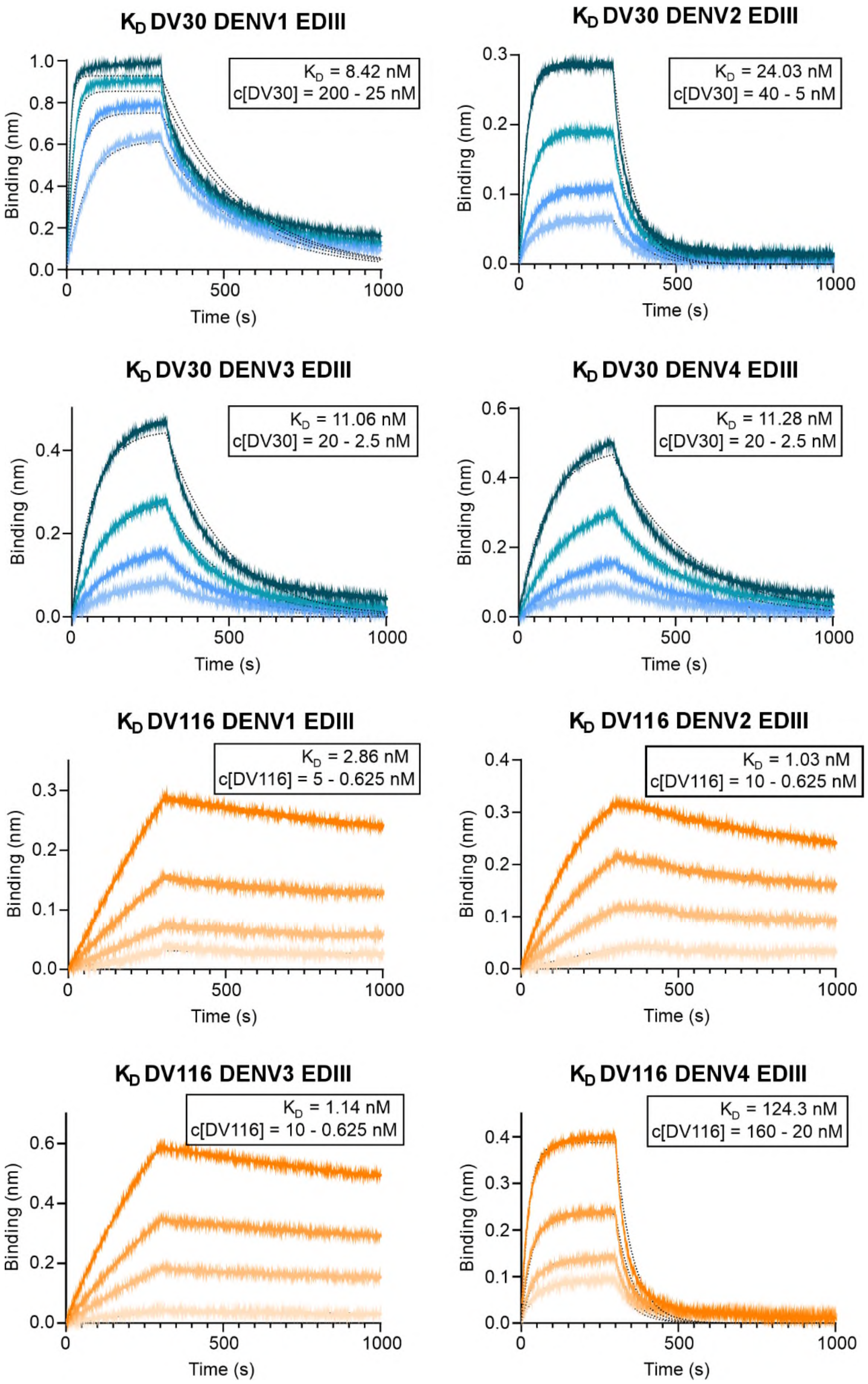


**Supplementary Figure 5**: Binding affinities of DV30 and DV116 to EDIII of different DENV serotypes. For biolayer interferometry (BLI)-based affinity measurements, biotinylated EDIII derived from four DENV serotypes were immobilized on streptavidin biosensors. Sensograms representing kinetic measurements using four concentrations of DV30 (shades of blue) and DV116 (shades of orange) ranging from 0.625 to 200 nM are shown.

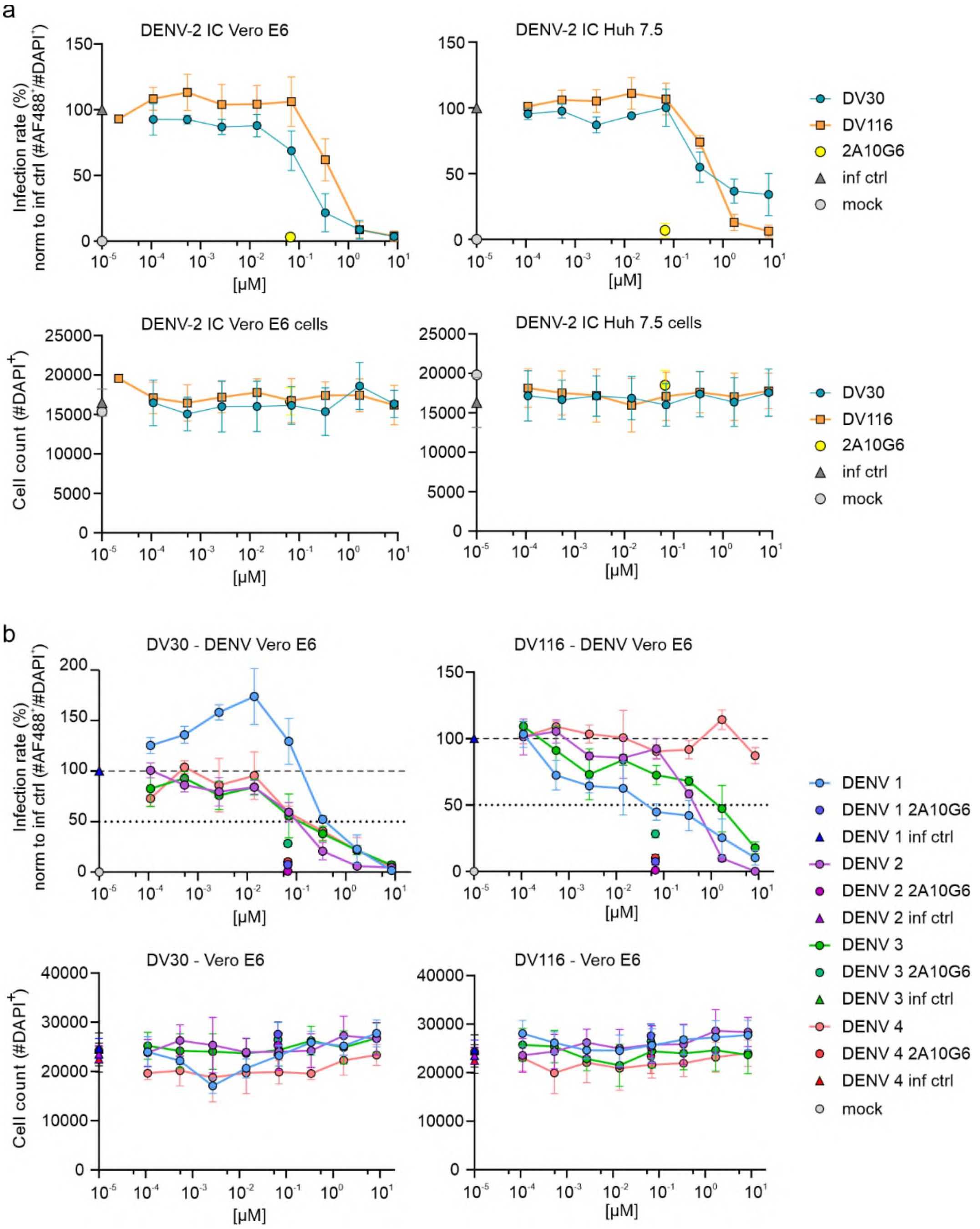



**Supplementary Figure 6:** Neutralization response of DV30 and DV116 against all four DENV serotypes in Vero and Huh7.5 cells. (**a**) Dose–dependent response curves of DV30 and DV116 against DENV-2 IC at MOI = 0.25. Virus was pre-incubated with five-fold serial dilutions of the Nbs, followed by infection of Vero and Huh7.5 cells, left and right panels, respectively. Infection was quantified 72 hpi for Vero cells and 48 hpi for Huh7.5 cells, by immunofluorescence staining against the DENV E protein. The monoclonal antibody 2A10G6 was used as a positive control at 68 nM. (**b**) Same experimental setting as in (**a**) but using clinical isolates for the different DENV serotypes at MOIs = 0.25 for 72 h in Vero E6 cells. Immunofluorescence staining was performed using the 4G2 antibody. Data are shown as mean ± SEM, N=3.

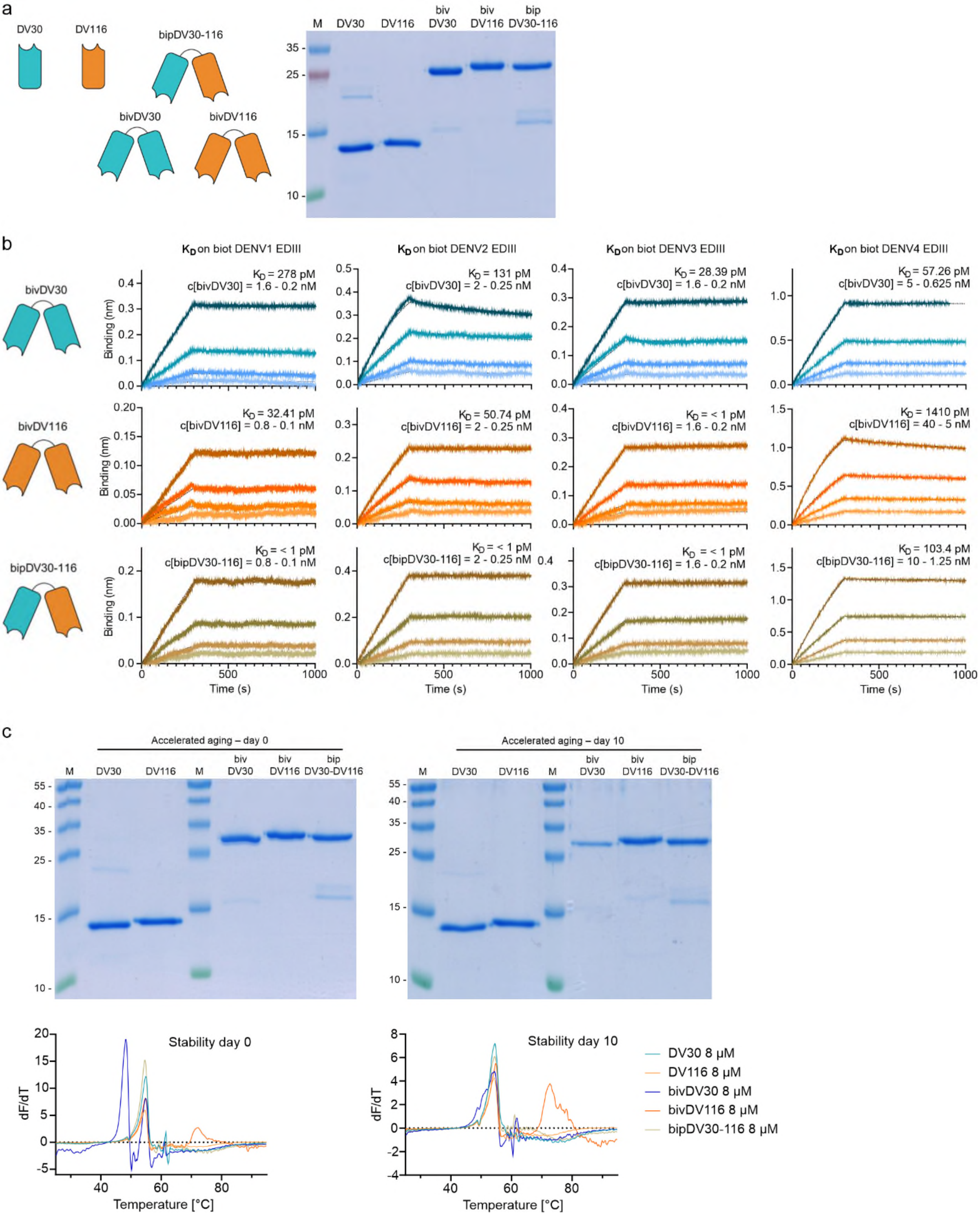



**Supplementary Figure 7**: Generation and biophysical characterization of bivalent and biparatopic Nbs. (**a**) Schematic sketch of monovalent Nbs (DV30, DV116) and bivalent/biparatopic Nbs (bivDV30, bivDV116, bipDV30-116) (left). Coomassie-stained SDS-PAGE of 1 µg DV30, DV116, bivDV30, bivDV116 and bipDV30 (right). (**b**) Biolayer interferometry sensograms of bivDV30 (upper panel, shades of blue), bivDV116 (central panel, shades of orange) and bipDV30-116 (lower panel, shades of brown) binding to on streptavidin tips immobilized with biotinylated EDIII of four DENV serotypes. Kinetic measurements were performed using four concentrations of purified Nbs ranging from 0.1 to 40 nM. (**c**) Stability analysis of DV30, DV116, bivDV30, bivDV116 and bipDV30-116. Coomassie-stained SDS-PAGE and differential scanning fluorimetry (DSF) analysis displaying fluorescence signal at 610 nm shown as first derivative for day 0 (left side) and after an accelerated aging period of 10 days at 37 °C (right side). Data are shown as mean value of three technical replicates (n = 3).

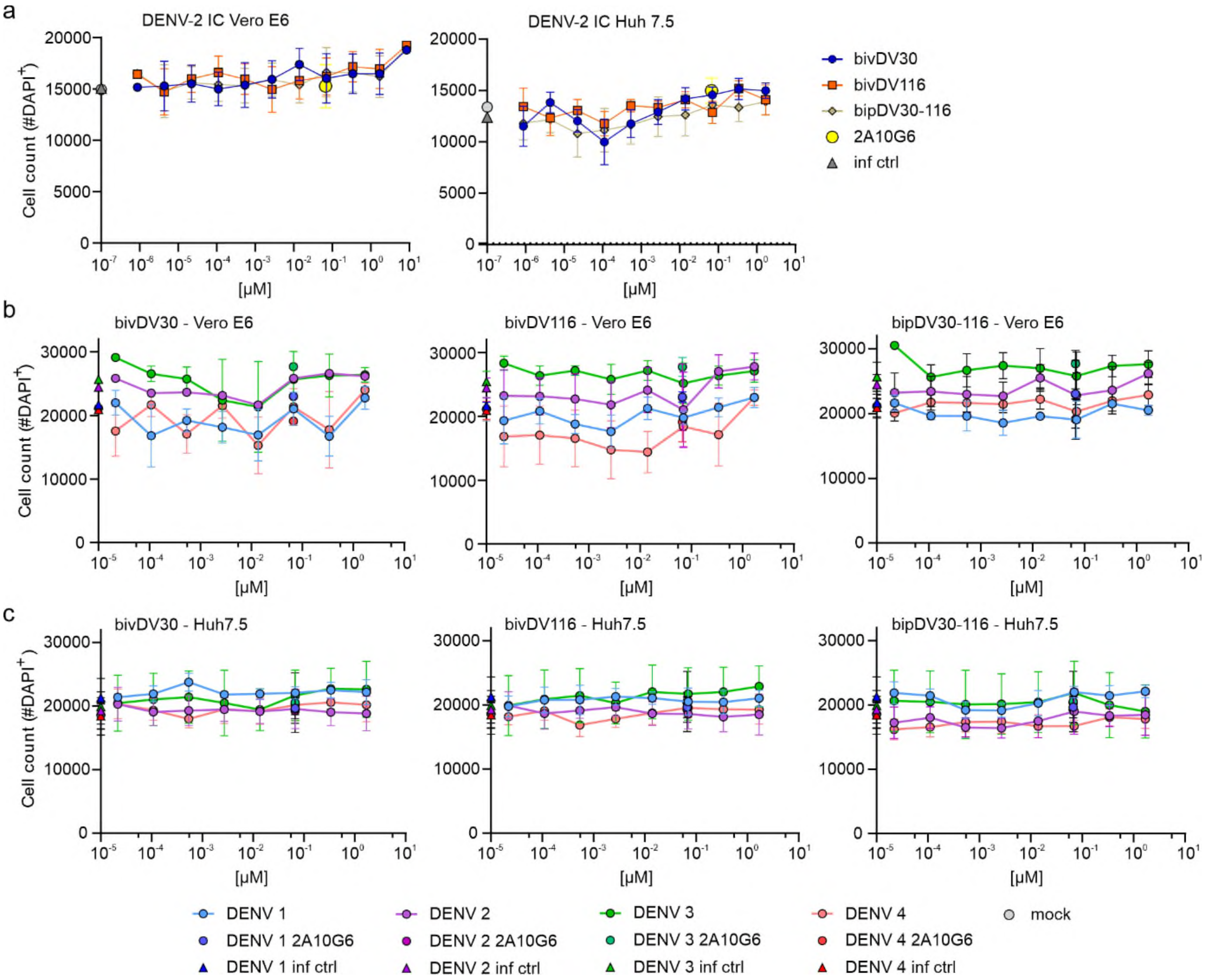



**Supplementary Figure 8**: Analysis of cell viability during Nb neutralization assays (NA). (**a**) Total cell number was assessed via DAPI nuclear staining of Vero E6 cells (left) and Huh7.5 cells (right) corresponding to NA performed with DENV-2 IC. (**b-c**) Identical to (**a**) for NA performed with clinical isolates of all four DENV serotypes, for Vero E6 (**b**) and for Huh7.5 cells (**c**). Data are shown as mean ± SEM; N=3.

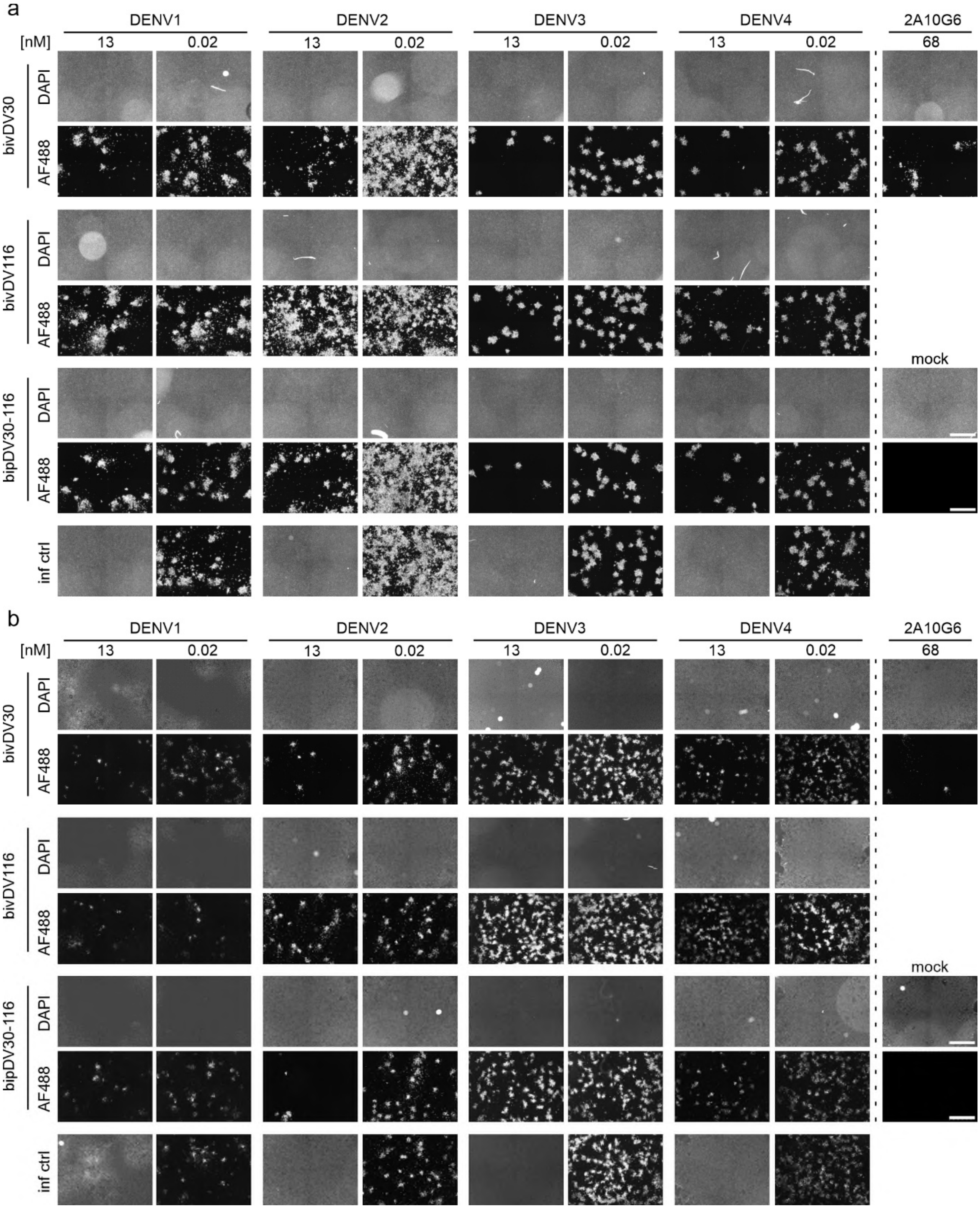


**Supplementary Figure 9**: Representative images of neutralization assays against the four DENV serotypes for the three Nb candidates. (**a**) Assay performed in Vero cells and (**b**) in Huh7.5 cells. inf ctrl = infection control. Scale bar: 1000 µm.

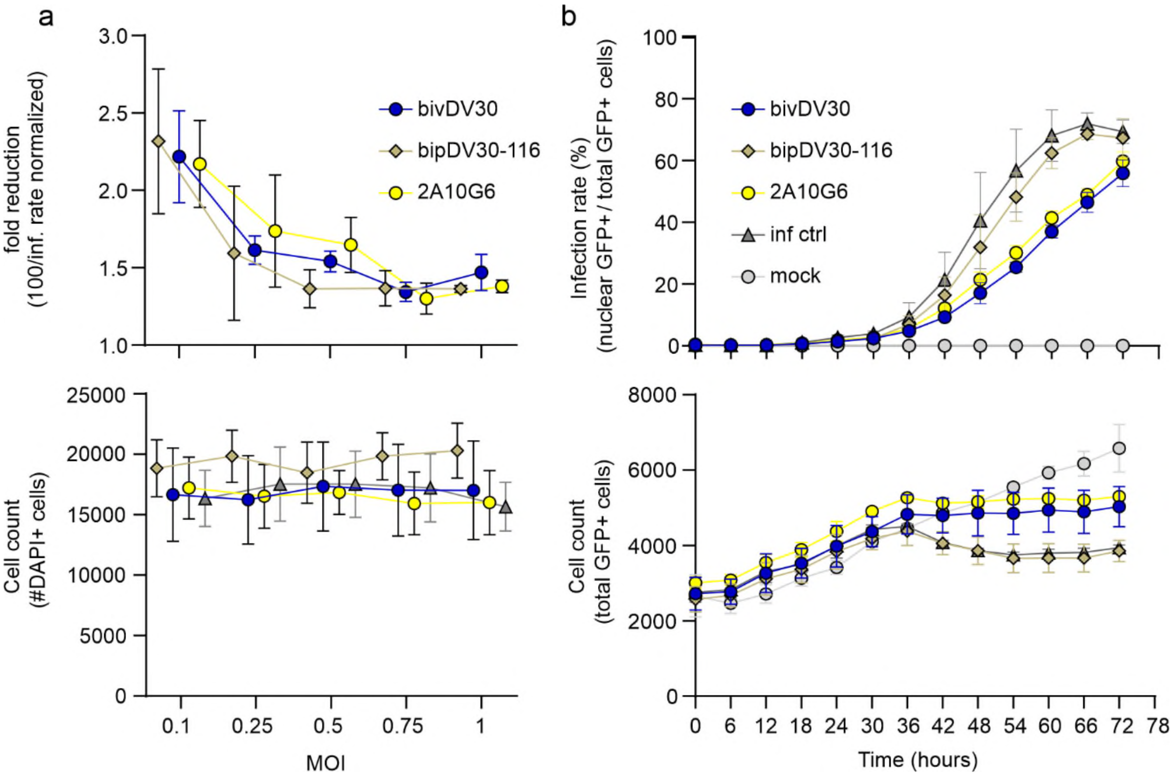


**Supplementary Figure 10**: Nb effect on the spreading of DENV-2 over time in cell culture.

(a) Fold reduction in DENV-2 infection following Nb treatment. Huh7.5 infection rates at each MOI were normalized to the corresponding untreated infection control (100%). Fold reduction was calculated by dividing the normalized infection rate of the control by that of each treatment. Higher values indicate greater inhibition of infection. Total cell number was assessed via quantitative DAPI staining (lower panel). (**b**) Time-resolved analysis of DENV-2 infection in Huh7 DENV-RC cells following Nb treatment. Viral spread at an initial MOI of 0.5 was monitored over 72 h. Images were acquired at 6 h intervals using the IncuCyte live-cell imaging system at ×10 magnification. Total cell numbers were determined by quantification of the GFP signal (lower panel) (**a-b**) Treatment included bivDV30, bipDV30-116, or the monoclonal antibody 2A10G6 at 68 nM. Data are shown as mean ± SEM, N=3.

### Supplementary Tables

**Supplementary Table 1:** $EC_{50}$ of DV30, DV32 and 2A10G6 on DENV-2 IC in Vero E6 cells

| Vero E6 cells DENV-2 IC | $EC_{50}$ (nM) |
| --- | --- |
| DV30 | 100 nM |
| DV32 | 630 nM |
| 2A10G6 | 2 nM |

**Supplementary Table 2:** Biolayer interferometry (BLI) determined affinities of DV30 and DV116 to EDIII domains of different DENV serotypes

| DENV Nbs | EDIII of DENV serotypes | $K_D$ [nM] | $k_a$ [$10^5$ $M^{-1}s^{-1}$] | $k_{dis}$ [$10^{-3}$ $s^{-1}$] | $R^2$ |
| --- | --- | --- | --- | --- | --- |
| DV30 | DENV-1 | 8.42 ± 0.07 | 5.76 ± 0.04 | 4.01 ± 0.00 | 0.961 |
| | DENV-2 | 24.03 ± 0.02 | 6.37 ± 0.06 | 15.32 ± 0.04 | 0.9856 |
| | DENV-3 | 11.06 ± 0.00 | 4.73 ± 0.05 | 5.23 ± 0.00 | 0.9849 |
| | DENV-4 | 11.28 ± 0.00 | 3.52 ± 0.02 | 3.97 ± 0.00 | 0.9879 |
| DV116 | DENV-1 | 2.86 ± 0.08 | 0.94 ± 0.02 | 0.27 ± 0.00 | 0.9984 |
| | DENV-2 | 1.03 ± 0.00 | 3.99 ± 0.01 | 0.41 ± 0.00 | 0.9983 |
| | DENV-3 | 1.14 ±0.00 | 2.26 ± 0.00 | 0.26 ± 0.00 | 0.9996 |
| | DENV-4 | 124.30 ± 1.86 | 1.44 ± 0.02 | 17.89 ± 0.07 | 0.9746 |

**Supplementary Table 3:** $EC_{50}$ of DV30 and DV116 for DENV-2 IC and DENV 1-4 clinical isolates in Huh7.5 and Vero E6 cells

| | **Vero E6 cells** | | **Huh7.5 cells** | |
|---|---|---|---|---|
| **$EC_{50}$ (nM)** | **DV30** | **DV116** | **DV30** | **DV116** |
| DENV-2 IC | 121 | 442 | 1099 | 607 |
| Iso DENV-1 | 342 | 49 | n.d. | n.d. |
| Iso DENV-2 | 82 | 413 | n.d. | n.d. |
| Iso DENV-3 | 208 | 898 | n.d. | n.d. |
| Iso DENV-4 | 179 | - | n.d. | n.d. |

**Supplementary Table 4:** Affinities of bivalent and biparatopic Nbs to EDIII of DENV serotypes

| DENV Nbs | EDIII of DENV serotypes | $K_D$ [pM] | $k_a$ [$10^5$ $M^{-1}s^{-1}$] | $k_{dis}$ [$10^{-5}$ $s^{-1}$] | $R^2$ |
| --- | --- | --- | --- | --- | --- |
| bivDV30 | DENV-1 | 278 ± 15.1 | 1.91 ± 0.09 | 5.31 ± 0.10 | 0.9982 |
| | DENV-2 | 131 ± < 0.00 | 18.19 ± 0.09 | 23.82 ± 0.11 | 0.9969 |
| | DENV-3 | 28.39 ± 4.78 | 2.16 ± 0.1 | 0.61 ± 0.07 | 0.9977 |
| | DENV-4 | 57.26 ± 1.98 | 1.11 ± 0.00 | 0.64 ± 0.02 | 0.9999 |
| bivDV116 | DENV-1 | 32.41 ± 10.63 | 2.10 ± 0.30 | 0.68 ± 0.20 | 0.9899 |
| | DENV-2 | 50.74 ± 1.22 | 9.37 ± 0.09 | 4.75 ± 0.00 | 0.9972 |
| | DENV-3 | < 1 ± 0.00 | 1.84 ± 0.09 | < 0.01 ± 0.00 | 0.9975 |
| | DENV-4 | 1414 ± 0.00 | 0.98 ± 0.00 | 13.90 ± 0.04 | 0.9995 |
| bipDV30-116 | DENV-1 | < 1 ± 0.00 | 1.9 ± 0.14 | < 0.01 ± 0.00 | 0.9958 |
| | DENV-2 | < 1 ± 0.00 | 1.62 ± 0.05 | < 0.01 ± 0.00 | 0.9988 |
| | DENV-3 | < 1 ± 0.00 | 1.73 ± 0.06 | < 0.01 ± 0.00 | 0.9986 |
| | DENV-4 | 103.80 ± 0.01 | 1.85 ± 0.00 | 19.16 ± 0.03 | 0.9998 |

**Supplementary Table 5:** Stability analysis (DSF) of monovalent, bivalent and biparatopic DENV Nbs

| | **Day 0** | | **Day 10** | |
| --- | --- | --- | --- | --- |
| **DENV Nbs** | **$T_{m1}$ (°C)** | **$T_{m2}$ (°C)** | **$T_{m1}$ (°C)** | **$T_{m2}$ (°C)** |
| DV30 | 54.9 | - | 54.5 | - |
| DV116 | 54.6 | - | 54.3 | - |
| bivDV30 | 48.3 | 54.8 | 54.5 | - |
| bivDV116 | 54.8 | 72.2 | 54.9 | 72.8 |
| bipDV30-116 | 54.6 | - | 54.5 | - |

**Supplementary Table 6** | Primer for Nb gene library generation

| Primer name | Sequence |
| --- | --- |
| **CALL001** | GTCCTGGCTGCTCTTCTACAAGG |
| **CALL002** | GGTACGTGCTGTTGAACTGTTCC |
| **FR1-1** | CATGGCNSANGTGCAGCTGGTGGANTCNGGNGG |
| **FR1-2** | CATGGCNSANGTGCAGCTGCAGGANTCNGGNGG |
| **FR1-3** | CATGGCNSANGTGCAGCTGGTGGANAGYGGNGG |
| **FR1-4** | CATGGCNSANGTGCAGCTGCAGGANAGYGGNGG |
| **FR1-ext1** | GTAGGCCCAGCCGGCCATGGCNSANGTGCAGCTGGTGG |
| **FR1-ext2** | GTAGGCCCAGCCGGCCATGGCNSANGTGCAGCTGCAGGA |
| **FR4-1** | GATGCGGCCGCNGANGANACGGTGACCNGNRYNCC |
| **FR4-2** | GATGCGGCCGCNGANGANACGGTGACCNGNGANCC |
| **FR4-3** | GATGCGGCCGCNGANGANACGGTGACCNGRCTNCC |
| **FR4-4** | GATGCGGCCGCRCTNGANACGGTGACCNGNRYNCC |
| **FR4-5** | GATGCGGCCGCRCTNGANACGGTGACCNGNGANCC |
| **FR4-6** | GATGCGGCCGCRCTNGANACGGTGACCNGRCTNCC |

**Supplementary Table 7** | Oligonucleotides for DENV-2 RNA quantification

| Primer name | Sequence |
| --- | --- |
| **DENV-2 NS5 FwP** | CTGGAACAGGGTGTGGATTC |
| **DENV-2 NS5 RevP** | CGCACCATTGGTCTTCTCTT |
| **PrimeTime® qPCR-ZEN™ Double-Quenched Probe** | 56-FAM/CAGTGGAAT/ZEN/CATGGGAGGAAATCCCA/3’IABkFQ |
| **DENV-2 NS5 standard curve gBlock** | CGACGGAAGACATGTTGACAGTCTGGAACAGGGTGTGGATTCAAGA<br>AAATCCATGGATGGAAGACAAAACTCCAGTGGAATCATGGGAGGAAA<br>TCCCATACTTGGGAAAAAGAGAAGACCAATGGTGCGGCTCACTGATC<br>GGGCTG |
